# Conditional surface exposition of Calnexin enables Antibody-Drug Conjugate Targeting in Liver Tumors

**DOI:** 10.64898/2026.11.30.770098

**Authors:** Xavier Le Guezennec, Anh-Tuan Nguyen, Joanne Chia, Hui Mun Loh, Keit Min Tham, Eve Zi Xian Ngoh, Guy P Heathers, Cheng-I Wang, Frederic Bard

**Affiliations:** Institute of Molecular and Cell Biology (IMCB), Agency for Science, Technology and Research (A∗STAR), 61 Biopolis Drive, Singapore, 138673, Republic of Singapore; Singapore Immunology Network (SIgN), Agency for Science, Technology, and Research (A∗STAR), 8A Biomedical Grove, Immunos, Singapore, 138648, Republic of Singapore; Albatroz Therapeutics Pte Ltd, Singapore, Republic of Singapore; Cancer Research Center of Marseille (CRCM), Marseille, France

## Abstract

Antibody-drug conjugates (ADC) have become an important therapeutic modality against cancer. While linker and cytotoxic payload are important for the safety and efficacy of ADC, the target plays a critical role in efficacy and toxicity, as it is often expressed on non-tumoral tissue. Here, we describe the development of ADC against Calnexin (CNX), an endoplasmic reticulum (ER) resident protein transported at the cell surface upon O-glycosylation to participate in extracellular matrix (ECM) degradation, creating a disease-state–dependent antigen. We find that CNX is essential for tumor growth and report the development of human CNX antibodies, which block ECM degradation and accumulate in tumors. Quantification of glycosylated CNX using a specific proximity-ligation assay in various liver tumors allows the selection of cancer cell lines and patient derived xenografts (PDX). CNX ADC demonstrates the ability to shrink tumors derived from cell lines and PDX. In sum, we report a new class of ADC against a conditionally surface-exposed target efficacious against liver cancer.

## Introduction

Antibody-drug conjugates (ADCs) have transformed the treatment of several solid tumors by coupling the specificity of monoclonal antibodies to potent cytotoxic payloads. Nearly all clinically validated ADC targets are proteins that reside constitutively at the plasma membrane, HER2 and TROP2 being the paradigm cases in breast and other epithelial cancers (1,2). This reliance on constitutive surface antigens carries two well-recognized limitations. First, because these proteins are also expressed, albeit at lower levels, in normal epithelia, on-target/off-tumor toxicity remains a major clinical liability: HER2-targeted ADCs, for instance, produce dose-limiting gastrointestinal and mucocutaneous adverse events attributable to HER2 expression in healthy tissue (2). Second, target antigen expression is frequently heterogeneous within and between tumors, which limits response rates and contributes to the emergence of antigen-low or antigen-negative escape clones (1,3). These constraints are especially acute in tumor types that lack a dominant, tumor-restricted surface antigen: with the exception of the HER2-positive subset, no ADC is currently approved for the majority of gastrointestinal tract cancers, including most pancreatic, hepatocellular, and HER2-negative gastric and colorectal tumors (3). There is therefore a clear need for new target and target classes that are intrinsically more tumor-selective, ideally antigens whose surface expression is itself a consequence of tumor-specific biology, rather than merely a matter of expression level.

Context-specific targets can be intracellular proteins that become surface-exposed only under specific conditions (4,5). A growing body of work has documented several endoplasmic reticulum (ER)-resident chaperones and oxidoreductases that become surface-exposed only in cancer cells. GRP78/BiP, calreticulin (CRT), GRP94, and members of the protein disulfide isomerase (PDI) family have each been reported at the plasma membrane of tumor cells, where they take on functions unrelated to their canonical role in ER protein folding acting, for example, as cell-surface signaling co-receptors or immunomodulatory “eat-me” signals (6–10). Calnexin (CNX) itself has also been noted at the cell surface (11–13).

The routes by which these ER-resident proteins reach the cell surface, however, remain poorly defined. For GRP78, proposed explanations include saturation of the KDEL retrieval system under ER stress, ER-stress-induced dispersion of the KDEL receptor from the Golgi, and a distinct, non-canonical Rab GTPase-dependent endosomal trafficking route that bypasses the Golgi altogether (7,14). Systematic mutagenesis of GRP78 has not identified a trafficking determinant responsible for its surface appearance. The lack of a coherent, generalizable mechanism has made it difficult to predict which ER-resident proteins are likely to become externalized in a given tumor context.

The GALA (GalNAc-transferase Activation) pathway has been correlated for at least one ER-resident protein externalization that is directly tied to tumor biology. GALA is an O-glycosylation regulatory pathway driven by the relocation of GALNT (polypeptide N-acetylgalactosaminyltransferase) enzymes from the Golgi to the ER, where they glycosylate both ER-resident and cell-surface substrates on residues normally shielded from this modification (15,16). GALA activation is detected in a large fraction of human breast, lung and liver tumors (17–19). This activity is not a passenger event: targeting a GALNT enzyme to the ER is sufficient to accelerate tumor expansion and matrix invasion in mouse models of liver cancer, in part through glycosylation-dependent activation of the metalloprotease MMP14 (19).

Among the additional substrates of GALA is CNX, a type-I membrane chaperone that normally resides in the ER. GALA-induced O-glycosylation of a cluster of glycosites in the membrane-proximal, N-terminal region of the CNX globular domain is both necessary and sufficient to drive translocation of a CNX-ERp57 complex to invadosomes at the plasma membrane. Surface CNX reduces disulfide bonds in the extracellular matrix (ECM), an activity essential for ECM degradation (12). Critically, this surface pool of CNX is essentially restricted to cancer cells: liver tumor cells display cell-surface CNX while adjacent healthy hepatocytes do not, and antibody-mediated blockade of CNX suppresses tumor growth and metastasis *in vivo* (12). In this sense, glycosylation acts as a molecular switch that converts an otherwise inaccessible intracellular protein into a surface-exposed, druggable antigen, a conditionally externalized intracellular protein whose availability as a target is dictated by tumor-cell-associated pathway rather than by expression level alone.

This mechanism is however not strictly confined to cancer. In rheumatoid and osteoarthritic synovial fibroblasts, the same GALA-driven relocation of GALNTs to the ER glycosylated CNX and drives its export to the cell surface, where it likewise promotes ECM degradation; anti-CNX antibodies block this activity and are protective of the cartilage in a mouse model of arthritis (11). This suggests that this conditionally externalized target may have applicability beyond oncology, in chronic inflammatory diseases characterized by pathological tissue remodeling.

Together, these observations position GALA-induced surface CNX as a candidate for a new class of ADC target: one that is tumor (or disease)-restricted not because of differential expression per se, but because its surface accessibility is conditional on a pathway that is selectively active in malignant or pathological cells. Such conditionally externalized antigens could in principle address two major limitations of current ADC targets, normal-tissue toxicity and antigen heterogeneity and may be particularly relevant for indications such as liver and other gastrointestinal tract cancers, where selective, well-tolerated ADC targets remain scarce.

In this report, we report the isolation of human antibodies against CNX using antibody phage display, report their characterisation, effect on ECM degradation and the generation of ADC and their efficacy *in vitro* on cell lines and patient derived organoids and *in vivo* on selected cell derived xenografts as well as liver cancer patient derived xenografts (PDX).

## Results

### Calnexin is essential for tumor growth

In the cancer context, others and we have proposed that CNX plays a tumor promoting role in glioblastoma, colorectal, hepatocellular and various other carcinomas (12,20–22). We proposed that GALA-glycosylated CNX translocates at the cell surface and promotes ECM remodelling (12). We also showed that liver tumor growth is delayed by treatment with anti-CNX antibodies. However, whether CNX is essential for tumor growth remains unclear. *CANX* is not an essential gene as depleted mice are viable and fertile (23,24). We thus proceeded to knock-out *CANX* using a CRISPR-based approach to target the first exon in Huh7 hepatocellular carcinoma cells (Fig 1A). The *CANX*^-/-^ clonal line isolated contains a 7-bp deletion in the first exon, generating a premature stop codon (Fig 1B). Immunoblotting confirmed the absence of Cnx protein (Fig 1C).

**Figure 1:**
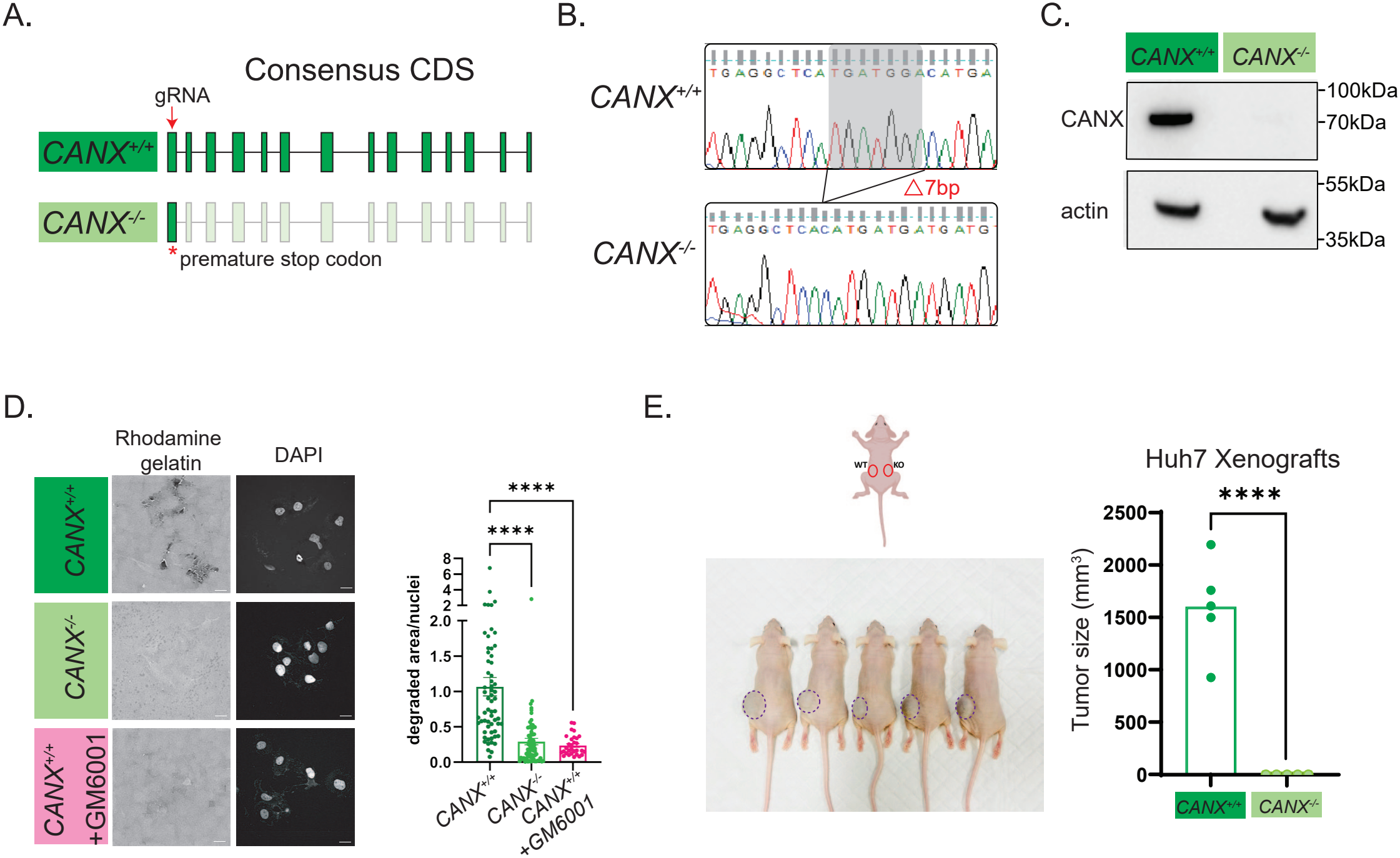
Calnexin knockout impairs hepatocellular carcinoma tumor formation and inhibits matrix degradation in Huh7 xenograft model. (A) Schematic of wild-type and predicted mutant *CANX* consensus coding sequences. (B) Genomic DNA sequencing of CRISPR-targeted regions shows 7bp deletion in the mutant *CANX* allele in Huh 7 cells. (C) Knockout efficiency verification of Calnexin from wild-type and mutant clone extract with western blot using anti-CNX commercial antibody (ab22595). An anti-actin loading control is provided (D) ECM degradation assay test: Wild-type and CNX mutant Huh7 cells were seeded on rhodamine-conjugated gelatine for 48 hours to investigate degree of matrix degradation; 10uM of GM6001/MMP inhibitor was used as a control. Degraded ECM was identified as a dark area on the gelatine (left panel). Quantification of the degradation area normalized against cell number (right panel). Scale bar = 20 μm (E) Xenograph study: 3 million of wild-type and CNX mutant cells (with 1:1 Matrigel) were injected subcutaneously into nude mice (left panel). Tumors were allowed to grow until they reached 1cm. The mice were sacrificed at day 27 and the dimension of the tumors were measured. Tumor volumes were calculated. Significance compared with control, ****p<0.0001 (right panel).

We next assessed the ECM degradation capacity of these cells, with a sandwich collagen/fluorescent gelatin degradation assay as described previously (12,25). Briefly, the degradation of a thin layer of fluorescent gelatin overlaid with unlabeled collagen fibers was quantified by image analysis. Parental Huh7 cells displayed the ability to degrade collagen/gelatin, which could be significantly reduced with 10 µM matrix metalloproteinase (MMP) inhibitor GM6001 (Fig 1D). Significantly, *CANX*^-/-^ HUH7 cells showed a marked reduction in degradation, comparable to the inhibition obtained with GM6001 (Fig 1D). These results confirm in a liver cancer cell line that CNX is indispensable for matrix degradation.

We then established a comparative xenograft study by subcutaneously injecting Huh7 or *CANX*^-/-^ HUH7 cells with matrigel into each flank of nude mice. Mice were monitored for tumor growth until they reached the size limit of 1 cm diameter. Strikingly, after 27 days, *CANX*^-/-^ HUH7 cells had not formed tumors, whereas parental Huh7 cells reached the critical threshold (Fig 1E). Thus, while CNX is not essential for cell growth or even for development, it is essential in this model for tumor expansion, strengthening the rationale for the development of CNX targeted, antibody-mediated therapeutics.

### Human antibodies against Calnexin efficiently blocks ECM degradation

To generate antibodies capable of engaging CNX, we screened a human Fab phage display library against the soluble domain of human CNX expressed recombinantly (Fig. 2A). Following two rounds of iterative panning, washing and elution, positive clones were identified by monoclonal ELISA against immobilized human CNX, and 15 unique anti-CNX Fab clones (1D3, 1D6, 1E1, 1E6, 2C6, 2G9, 2G12, 2H5, 2H6, 3D1, 3F8, 3F9, 4G9, 5A3, 5E8) were carried forward for further characterization (Sup Fig 1A). Fabs were reformatted as full-length human IgG1s, and their binding affinity for recombinant CNX-His was determined by ELISA (Fig. 2B). In ELISA, EC50 values spanned more than two orders of magnitude across the panel, from 0.32 nM for clone 1E6 to 41.4 nM for clone 1E1, indicating a broad range of affinities among the selected antibodies. Biolayer interferometry (BLI) established Kd down to 24 pM for clone 1D3 and in the low nM range for other clones (Fig. 2C).

**Figure 2:**
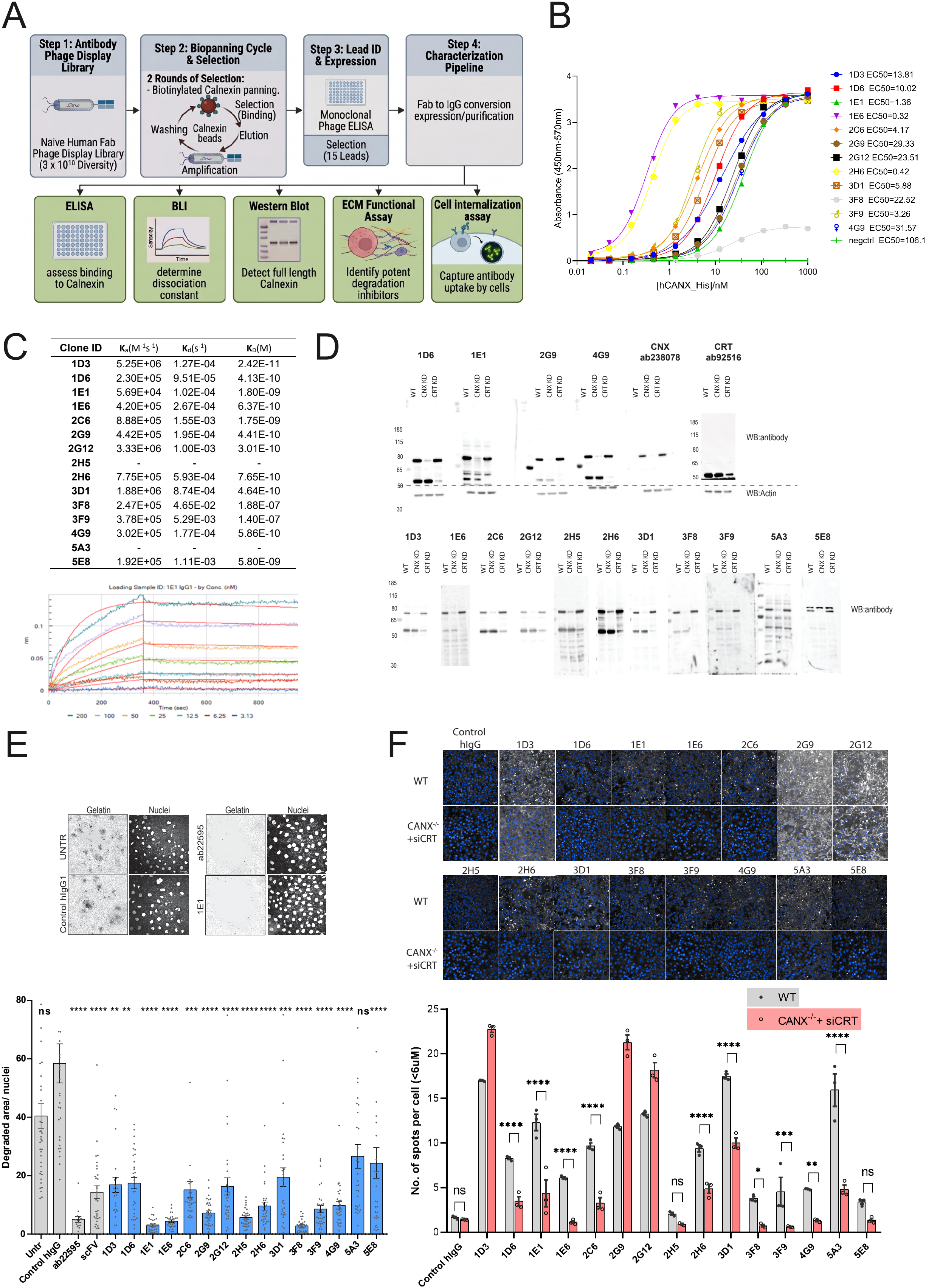
Selection of Human Calnexin antibodies who inhibit ECM degradation. **(A)** General workflow of human antibody phage display screening campaign. **(B)** ELISA EC50 curve of selected antibodies in IgG format against Calnexin Antigen His tagged (CNX-His) at variable concentration. 2H5, 5A3 and 5E8 were excluded in this analysis on basis of limited specificity in western blot. **(C)** Antibody binding characteristics estimation from biolayer interferometry measurements of selected IgG binding soluble Calnexin. BLI sensorgram trace is presented for 1E1 IgG antibody. **(D)** Western Blot testing with selected antibodies in IgG format: HeLa cell extracts either wild-type (WT) or transfected with siRNA targeting calnexin (CNX KD) or calreticulin (CRT KD) were resolved by SDS-PAGE and probed with the indicated human anti-CNX antibodies. Commercial antibodies against CNX (ab238078) and CRT (ab92516) are shown as positive controls. An anti-actin loading control is provided for the top panel. A ladder Size in kDa is indicated. **(E)** ECM degradation assay test. Huh7 Cells were seeded on Collagen I/fluorescent gelatin sandwich layers and incubated with the indicated antibodies (10 μg/mL) for 48 h. The degraded gelatin area (visible as black spots) was measured and normalized to the nuclei count. Top: Representative fluorescence images of gelatin and nuclei for untreated cells (UNTR), a human IgG1 isotype control (Control hIgG1), a commercial anti-CNX control (ab22595), and the 1E1 antibody. Scale bar = 20 μm. Bottom: Quantification of the degraded area per nuclei. Data are presented as the mean ± SEM from two biological replicates, with 10– 22 individual measurements per replicate. Gray bars represent control conditions (untreated, Control hIgG, commercial ab22595, and a previously described anti-CNX scFv (11,12)), while blue bars represent outcome with cells treated with isolated identified human anti-CNX antibodies in IgG format. Statistical significance was determined with a Kruskal wallis test against Control hIgG. **(F)** Antibody internalisation assay. Live 3T3 v-Src and previously characterized 3T3 v-Src CANX−/− cells treated with CRT siRNA were incubated with the indicated antibodies for 4 hours (12). Following incubation, cells were washed, fixed, and permeabilised. Internalised antibodies were visualised using an Alexa Fluor 647-conjugated secondary antibody, and nuclei were counterstained with Hoechst. Representative fluorescence micrographs for each antibody treatment are shown, with the antibody signal displayed in white and nuclei in blue. Scale bar= 20 μm. Quantification of internalised antibody spots per cell is presented as mean ± SEM from triplicate measurements. Statistical significance was determined with two way ANOVA (**** *P* < 0.0001; *** *P* < 0.001,** *P* < 0.01, * *P* < 0.05 ns, not significant).

Each IgG1 was tested by immunoblot against lysates from parental Huh7 cells and from Huh7 cells depleted of either CNX (CNX KD) or the closely related ER chaperone calreticulin (CRT KD) (Fig 2D). All 15 clones recognized a band (MW≅75kD) that was selectively lost in CNX KD lysates but retained in CRT KD lysates, mirroring the pattern obtained with a commercial anti-CNX antibody (ab238078). However, most of the selected antibodies cross-reacted with calreticulin (MW≅55kD) as confirmed with blotting with control CRT antibody (ab92516).

Next we tested whether these CNX antibodies could block ECM degradation, using the fluorescent sandwiched collagen/gelatin degradation assay described above (Fig 1D). The commercial CNX antibody ab22595 suppressed ECM degradation relative to untreated cells and the isotype control, as expected (Fig 2E, Sup Fig 1C) (11,12). Among the 15 phage display-derived antibodies, most notably 1E1, 1E6 and 3F8 reduced ECM degradation to a similar extent than ab22595, while others (1D3, 1D6, 2C6, 2G12, 3D1, 5A3 and 5E8) had comparatively more modest effects (Fig 2E, Sup Fig 1C).

To determine whether these antibodies are internalised, we performed a live-cell internalisation assay in GALA activated cells (Fig 2F). For this, we utilised 3T3 v-Src cells, which express GALA *O*-glycosylated calnexin (CNX) and localise CNX to the cell surface within invadosomes (12). v-Src is an established activator of the GALA pathway (26). As a specificity control, we used previously characterised 3T3 v-Src CANX^−/−^ cells subjected to additional calreticulin (CRT) knockdown (siCRT) to ensure the complete depletion of both antibody targets detected in our western blot analyses (12). Following a 4-hour live incubation with the candidate antibodies, unbound antibody was washed away, and the internalised signal was detected and quantified post-permeabilisation. Compared to the 3T3 v-Src cells, the CANX^−/−^ + siCRT double-deficient cells exhibited a significant reduction in intracellular signal for antibodies 1D6, 1E1, 1E6, 2C6, 2H6, 3D1, 3F8, 3F9, 4G9, and 5A3. Notably, the greatest differential in antibody signal between 3T3 v-Src cells and CANX−/− + siCRT was observed for clones 1E1, 3D1, and 5A3.

Clone 1E1 was selected for downstream ADC development on the basis of its potent ECM-degradation-blocking activity, together with its specificity and developability profile, rather than on binding affinity alone. To evaluate whether the anti-calnexin antibody 1E1 can selectively target tumors *in vivo*, 1E1 was conjugated to Alexa Fluor 680 and intravenously administered to NSG mice bearing subcutaneous HepG2 hepatocellular carcinoma xenografts. Whole-body and ex vivo fluorescence imaging were subsequently performed using the IVIS Spectrum imaging system (Sup Fig 2A). Strong fluorescence signals were detected in HepG2 tumors one day after administration of 1E1-680, whereas minimal signal was observed in mice receiving the control human fluorescent IgG1 conjugate. Ex vivo imaging of dissected tissues confirmed preferential accumulation of 1E1 within tumor tissues, with substantially lower fluorescence detected in normal organs, confirmed by quantitative analysis and comparison between non-tumor tissues for 1E1 and a control conjugated antibody (Sup Fig 2B). These findings indicate 1E1 accumulation in tumor tissue *in vivo*.

### Detection of glyco-CNX by Proximity Ligation assays reveals broad distribution in liver tumors

To identify tumors with elevated glycosylated CNX, we sought to develop a specific assay applicable to histological samples. Earlier work demonstrated that GALNT1 or GALNT2 expression in the endoplasmic reticulum (ER) drives the addition of Thomson Nouveau (Tn) glycan (a single N-acetylgalactosamine residue) on CNX. Through glycoproteomic profiling, several specific O glycosylation sites on CNX were identified in the N-terminal portion (Fig 3B) (12). We reasoned that a proximity ligation assay (PLA) could provide *in situ* identification of Tn-glycosylated CNX.

**Figure 3:**
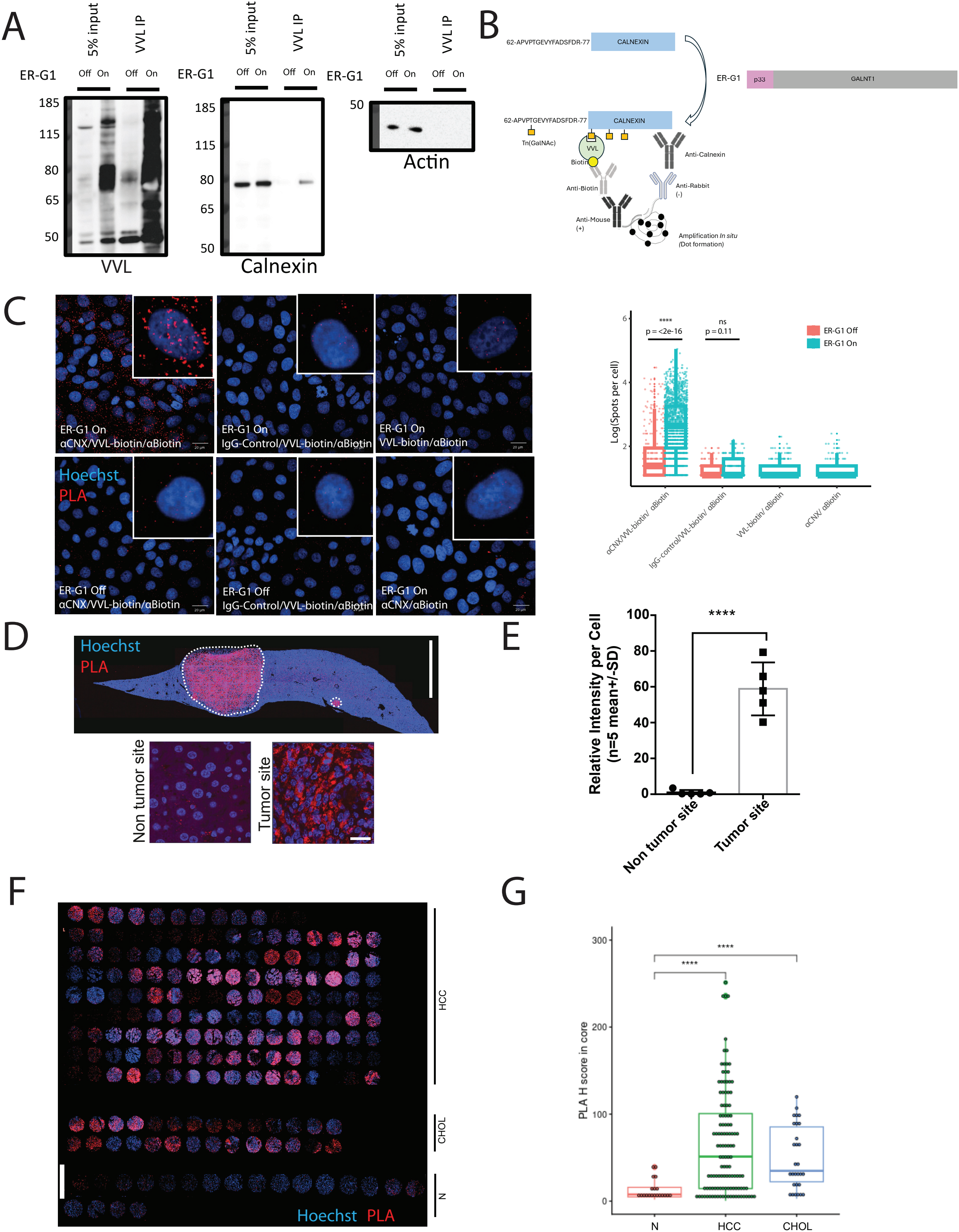
In situ proximity ligation assay (PLA) detects CNX Tn O-Glycosylation in liver tumors. **(A)** Lectin pulldown assay testing CNX Tn O-glycosylation presence in huh7 ER-G1 inducible cell line model. Huh7 ER-G1 cell lysates in the ‘off’ (lane 1) and ‘on’ (lane 2) states are shown alongside corresponding VVL pulldown eluates (lanes 3 and 4). (Left) Western blot probed with biotinylated Vicia villosa lectin (VVL) to detect total Tn glycosylation. (Middle) The same samples probed with an anti-CNX antibody to track target enrichment. (Right) The same samples probed with an anti-Actin antibody as a loading control. Molecular weight markers are indicated on the left in kilodaltons (kDa). **(B)** Schematic representation of the CNX PLA principle: In normal conditions, CNX exhibits minimal Tn O glycosylation due to the absence of GALNT1 in the endoplasmic reticulum (ER). Stable expression of GALNT1, fused to the ER-targeting domain of MHC class II p33 under a Tet-on system, induces Tn glycosylation on specific O-glycosylation sites of CNX, as previously demonstrated on Threonine 66 (ER-G1) (12). Detection of Tn O-glycosylation on CNX relies on the proximity presence of a biotinylated-VVL lectin and a CNX antibody. An intermediate anti-biotin antibody converts the lectin signal into an antibody-PLA compatible signal. PLA-compatible antibodies conjugated with specific oligonucleotide sequences can then bind to CNX and anti-biotin antibodies. When both oligonucleotides antibodies are in close proximity, ligation of DNA fragment, rolling circle amplification and hybridization of fluorescent complementary probe generate a detectable signal as a dot, confirming Tn glycosylation presence or absence on CNX. **(C)** (Left) Representative images of CNX Tn PLA signal outcome and Hoechst nuclear staining in Huh7 inducible ER-G1 cells under non-induced (ER-G1 off) and Tet-on-induced (ER-G1 on) conditions. Cells were subjected to PLA process flow with a CNX antibody, biotinylated VVL lectin, and an anti-biotin antibody. Control PLA images are shown using a rabbit isotype IgG control antibody in place of the CNX antibody, alongside biotinylated VVL lectin and anti-biotin antibody. Additional control conditions for ER-G1 on cells include omission of one detection reagent and testing with solely CNX antibody/anti-biotin antibody or biotinylated VVL lectin/anti-biotin antibody. Inset depicts a zoom in image of one representative cell in the global image. Scale bar = 20μm. Images settings are constant for all presented images. (right) Quantification of PLA signals under various conditions. High-content imaging analysis was used to quantify the number of PLA spots produced per nucleus across 24 images per condition. Spot counts per cell were log-transformed for improved visualization purpose. The boxplot represents the median signal from the cell population, while individual points indicate spot counts detected in single cells. Statistical significance between ER-G1 on and ER-G1 off tested conditions was assessed using the Wilcoxon test, with P-values and significance levels indicated where applicable. **(D)** (Top) Representative CNX Tn PLA signal in an FFPE liver tumor section obtained from a mouse hydrodynamically injected with a Sleeping Beauty plasmid system expressing ER-G1/shp53/NRas-G12V, as previously described (12,19,34). Scale bar = 2 mm. (Bottom) High-magnification views highlighting tumor and adjacent non-tumor regions. Scale bar = 20 μm **(E)** Quantification of relative PLA signal per cell for tumor and non tumor regions on basis of 5 random sites as shown in D. Statistical significance between ER-G1 on and ER-G1 off tested conditions was assessed using t-test, significance levels **** for P<0.0001. **(F)** Representative images of the CNX Tn PLA signal and Hoechst nuclear counterstaining across human tissue microarray BC03118b: Cores comprise hepatocellular carcinoma (HCC), cholangiocarcinoma (CHOL), and healthy normal (N) liver biopsies. Scale bar = 2 mm. **(G)** Core quantification of CNX Tn PLA digital H-score for each category as shown in F. Statistical significance compared to the normal (N) cohort was assessed using a Student’s t-test **** for P<0.0001.

A doxycycline inducible ER localized-GALNT1 (ER-G1) Huh7 stable cell line which mimics GALA activation was used to validate the PLA assay. Marked Tn glycosylation was present in ER-G1 induced (ER-G1 On) extracts as detected by Vicia Villosa lectin (VVL, a lectin specific for Tn) blotting (Fig 3A). VVL-based pulldown assay confirmed glycosylation of CNX in the ER-G1 “on” state, but not in the “off” state.

In order to detect Tn-glycosylated CNX with a PLA assay, we employed a biotinylated VVL lectin in tandem with an anti-biotin antibody. This VVL/anti-biotin complex, alongside a specific anti-CNX antibody, was integrated into a standard PLA workflow utilising oligonucleotide-conjugated secondary antibodies (Fig 3B). Before ER-G1 induction (off condition), PLA spot formation was minimal, by contrast upon ER-G1 induction (ER-G1 on), a significant amount of PLA spots per cell was observed (Fig 3C). Omitting one component from anti-CNX/VVL-biotin/anti-biotin combination resulted in background PLA signals in the ER-G1 on condition. Moreover, substituting the anti-CNX antibody with an isotype-matched control (anti-rabbit IgG/VVL-biotin/anti-biotin) abolished any discernible differences in PLA signal between the ER-G1 ‘on’ and ‘off’ conditions, further substantiating the fidelity of the assay.

We next applied the PLA assay to formalin-fixed paraffin-embedded (FFPE) murine liver tumour sections generated from mouse subjected to hydrodynamic injection of sleeping beauty plasmid encoding constitutive ER-G1, NRas-G12V and anti-p53 small hairpin RNA (shRNA). Strikingly, tumor regions showed abundant PLA signal for glycosylated CNX whereas non tumor regions of the liver had a low PLA signal level (Fig 3 D&E). We extended this PLA methodology to a human tissue microarray (TMA; BC03118b) encompassing diverse clinical biopsies of hepatocellular carcinoma (HCC) and cholangiocarcinoma. The majority of the carcinoma cores for both types of cancer exhibited significantly elevated PLA H-scores for glycosylated CNX in contrast to normal liver tissue from healthy controls, which uniformly displayed low, baseline H-scores (Fig 3F&G). We next quantified glycosylated CNX on an additional HCC TMA comprising cores of progressive histological grades (Sup Fig 3A). This analysis highlighted a statistically significant increase in H-scores within hyperplastic, Grade II, and Grade III HCC cores relative to normal controls (Sup Fig 3B). Notably, we observed a progressive increase in the fraction of cores exhibiting the highest tier of PLA H-scores spanning Grade I to III and metastatic disease; conversely, such high-level staining was very low in normal, hyperplastic, or inflamed cores (Sup Fig 3C).

Taken together, these data validate our PLA assay as a robust method for detection of glyco-CNX and highlight its marked prevalence within both murine and human liver malignancies.

### 1E1 conjugated to MMAE specifically kills tumor cells: SNU-5 and HuCCT1

The initial evaluation of naked CNX antibodies on established tumor xenografts resulted in limited inhibitory effects, by contrast with the effect observed at early stages of tumorigenesis (12). The inhibitory effect of the antibody on ECM degradation was apparently not sufficient to induce significant tumor cell death. However, we observed rapid antibody internalisation in cell lines (Fig 2F) and antibody accumulation of *in vivo* tumors (Sup Fig 2). We thus reasoned that Cnx could be a target for an antibody drug conjugate (ADC) approach.

To evaluate the potency of such an approach, we developed an ADC with the drug-linker MC-Val-Cit-PAB-MMAE (maleimidocaproyl - valine - citrulline -p-aminobenzyloxycarbonyl - monomethyl auristatin E) conjugated to reduced cysteine residues of the anti-CNX 1E1 antibody, with a drug-to-antibody ratio (DAR) of 3.8. To assess cytotoxicity, we sought cell lines with significant expression of glycosylated CNX. A PLA assay was performed on a tissue microarray with cell line-derived xenograft (CDX) cores (provided by Crown Bioscience) (Fig 4A). This screen revealed elevated levels of glycosylated CNX, with H-scores exceeding 150, in HuCCT-1 and PLC/PRF5 (hepatic cancer), OE-19 and KYSE-270 (oesophageal cancer), HT-29 (intestinal cancer), Capan-1 and Capan-2 (pancreatic cancer), and SNU-5 (gastric cancer). Due to convenience of cell culture, we concentrated our ADC testing on the gastric SNU-5 cells and the intrahepatic cholangiocarcinoma HuCCT-1 cells. HuCCT-1 cells treated *in vitro* with 1E1-MMAE for 4 days demonstrated a reduction in cell confluence, yielding an IC50 value of 23 nM (Fig 4B). Brentuximab vedotin, an established anti-CD30 ADC utilized in lymphoma therapy that features an MMAE payload and a DAR of 4 exhibited minimal effect on cell confluence across all tested concentrations, resulting in an IC50 of 290 nM.

**Figure 4:**
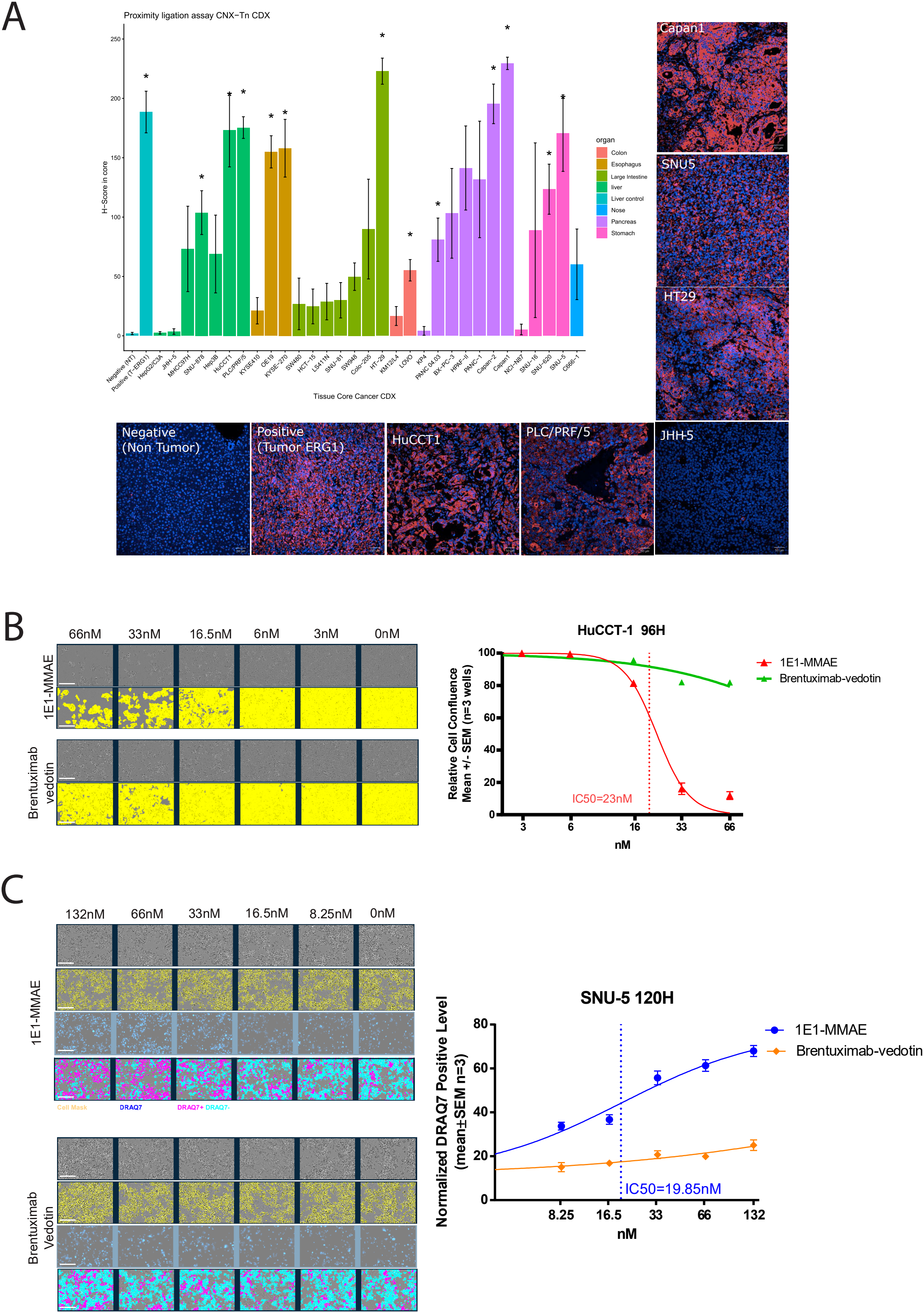
Target validation and *in vitro* efficacy of the CNX-targeted ADC (1E1-MMAE). **(A)** Detection of CNX Tn O-glycosylation via in situ proximity ligation assay (PLA) on CDX tumor microarray (TMA-CP-MX-006). Data are presented as mean H-score ± SEM for each CDX core. Healthy liver and ER-G1/shp53/NRas-G12V liver tumor regions serve as negative and positive controls, respectively. Statistical significance was determined via Student’s t-test compared to the negative control (* *P* < 0.05). Representative images show Hoechst nuclear staining (blue) and CNX Tn PLA signal (red) for selected CDX models. Scale bar = 50μm **(B)** *In vitro* confluence analysis of HUCCT-1 cells treated with varying concentrations of 1E1-MMAE or brentuximab-vedotin for 96 hours. (Left) Representative high-definition phase-contrast images and confluence detection masks (yellow) are shown. Scale bar = 500 μm (Right) Dose-response curves based on relative cell confluence. Data represent mean ± SEM of triplicate wells, with dashed lines indicating IC50 values. **(C)** *In vitro* cytotoxicity analysis of SNU-5 cells treated with varying concentrations of 1E1-MMAE or brentuximab-vedotin for 120 hours. (Left) Representative high-definition phase-contrast images as well as total cell masks (yellow), DRAQ7 dead cell stain (blue), DRAQ7-negative masks (cyan), and DRAQ7-positive masks (purple) are provided. Scale bar = 500 μm (Right) Dose-response curves of the normalized DRAQ7 % positive cell population. Data represent mean ± SEM of triplicate wells, with dashed lines indicating IC50 values.

SNU-5 cells are semi-adherent and typical confluence monitoring was not as suitable as in HuCCT-1 for monitoring ADC effects. We thus quantified the cytotoxic potency of 1E1-MMAE over 5 days in SNU-5 cells using DRAQ7, a cell death marker. 1E1-MMAE markedly elevated the fraction of DRAQ7-positive cells, yielding an IC50 of 20 nM (Fig 4C). Conversely, Brentuximab vedotin remained poorly efficacious, showing a minor effect and only at the highest concentration of 133 nM, rendering the dose-response curve fit unreliable for IC50 determination.

### 1E1-ADC is efficacious *in vivo* on CDX

Next, the efficacy of 1E1-MMAE was tested *in vivo* on HuCCT-1 and SNU-5 xenografts (Fig 5A). The xenografts were allowed to reach 100 mm^3^ before once-weekly administration at 7,5 mg/kg over four consecutive weeks (Fig 5B-C). In the HuCCT-1 model, treatment resulted in complete tumor regression, whereas control tumors kept growing. Consistently, all treated animals survived the control animals, who reached endpoint criteria earlier (Fig 5B). Importantly, no significant body weight loss was observed, suggesting good tolerability of the ADC. 1E1-MMAE injections also produced complete tumor regression in the SNU-5 gastric cancer model. Treated animals exhibited prolonged survival and maintained stable body weight throughout the treatment period. Together, these results demonstrate potent antitumor activity of 1E1-MMAE across multiple CNX-positive tumor types and establish a proof-of-concept for CNX-directed ADC therapy.

**Figure 5:**
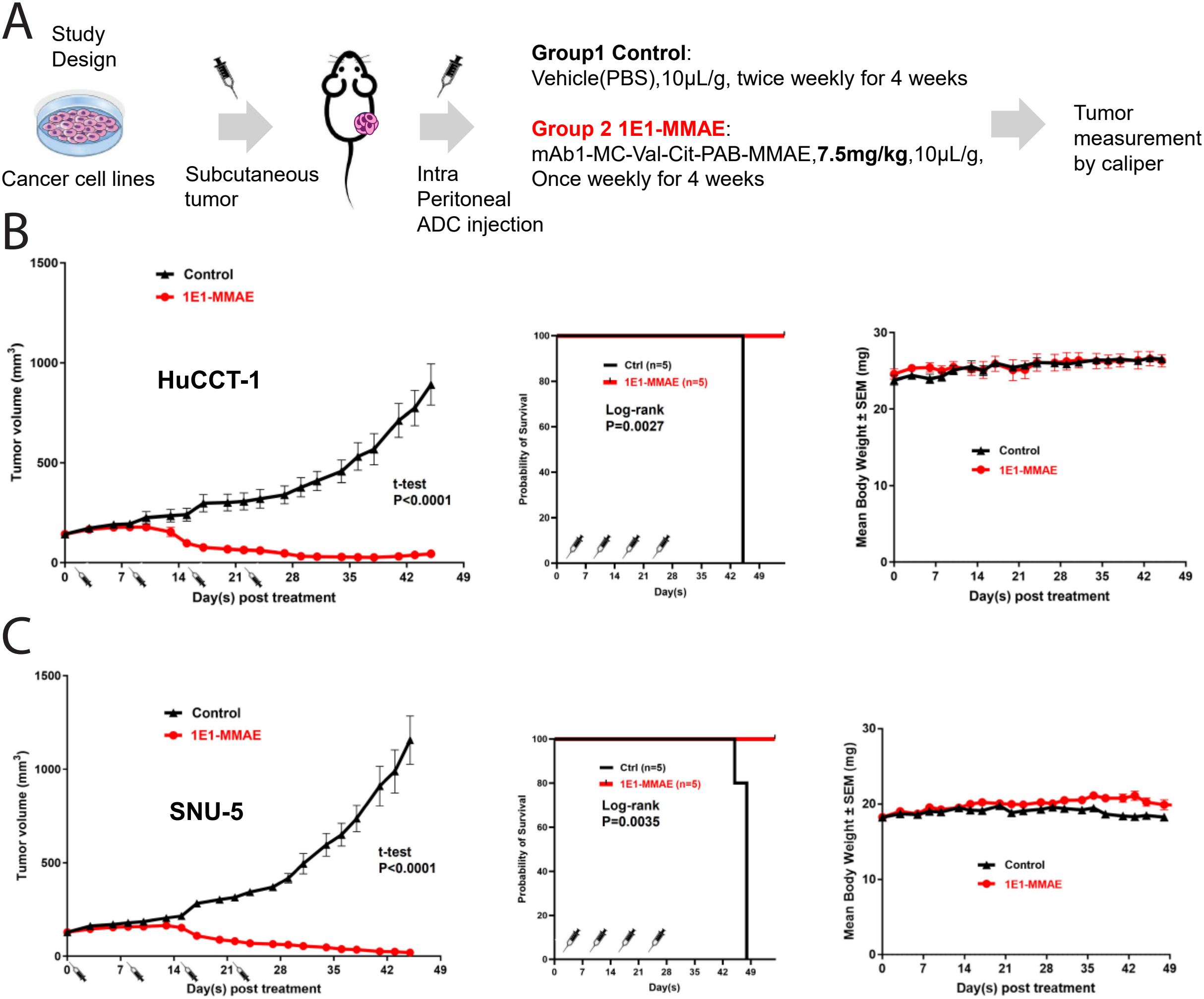
*In vivo* efficacy of CNX-targeted ADC (1E1-MMAE) in CDX tumor models. **(A)** Schematic of the study design for *in vivo* evaluation of 1E1-MMAE in CDX models. **(B)** Antitumor activity of 1E1-MMAE in the HuCCT-1 human cholangiocarcinoma CDX model. (Left) tumor volume (middle) survival analysis, (right) body weight. Data are presented as mean ± SEM for n=5. **(C)** Antitumor activity of 1E1-MMAE in the SNU-5 human gastric adenocarcinoma with tumor volume (Left), survival analysis (middle) and body weight measurements (right). Data are presented as mean ± SEM for n=5.

To determine the relationship between dose and therapeutic efficacy, HuCCT-1 tumor-bearing mice were treated with escalating doses of 1E1-MMAE ranging from 1 to 10 mg/kg using either single-dose or double-dose schedules (Sup Fig 4A-C). Tumor growth inhibition was observed in a dose-dependent manner. Significant suppression of tumor growth was observable by day 14 in animals receiving doses of 2.5 mg/kg or greater. Increasing efficacy was observed with escalating doses, with the most durable responses achieved at 10 mg/kg. Analysis of tumor-to-control (%T/C) ratios further confirmed the antitumor activity at higher dose levels (Sup Fig 4B). Comparison between single-dose and double-dose regimens revealed no substantial differences in efficacy. Collectively, these studies demonstrate a clear dose-response relationship and support the selection of higher dose levels for subsequent efficacy studies.

### 1E1-ADC is efficacious *in vivo* on liver cancer patient PDX model

Cell line xenografts represent specific models that may not always recapitulate patient tumor biology. To test the ADC in liver cancer patient-derived xenograft (PDX), we first screened a liver cancer PDX tumor microarray (TMA) for the expression of O-glycosylated CNX using the PLA assay. Variable PLA signal intensities were observed among the 64 PDX models, indicating heterogeneous expression of O-glycosylated CNX. Representative PLA staining patterns from four selected liver cancer PDX models are shown, including LI6675 (hepatocellular carcinoma with extensive necrosis and adjacent nodular cirrhosis), LI1098 (hepatocellular carcinoma), LI6601 (Cholangiocarcinoma), and LI6306 (hepatocellular carcinoma/ intrahepatic cholangiocarcinoma) (Sup Fig 5A).

To test in vitro the susceptibility to CNX-targeted ADC, tumor cells derived from these PDX models were evaluated in a 3D methylcellulose clonogenic assay following treatment with 1E1-MMAE. Cells were exposed to increasing concentrations of ADC (0–133nM) for 5 days, and cell viability was measured using the CellTiter-Glo assay (Sup Fig 5B). Dose-dependent growth inhibition was observed in all tested models, although the magnitude of response varied among tumors. Among the screened tumors, LI1098, LI6601, LI6306 and LI6675 demonstrated sensitivity to E1-MMAE, with IC₅₀ values of 13, 33.1, and 33nM and 130nM respectively. Models LI1098, LI6601, LI6306 exhibited relatively high PLA and low IC50 signals as compared to LI6675 which produced a low PLA level and high IC50, suggesting a relationship between O-glycosylated CNX expression and ADC responsiveness.

Based on their biomarker profiles and *in vitro* sensitivity, LI1098, LI6601, and LI6306 were selected for subsequent *in vivo* efficacy studies (Figure 6A). Based on the efficacy and tolerability data on the CDX models, we selected a single injection at 10 mg/ml on tumors reaching 150 mm^3^. The tumor volumes were then monitored. In the LI1098 hepatocellular carcinoma model, 1E1-MMAE achieved a tumor growth inhibition (TGI) of 40% and significantly delayed tumor progression relative to vehicle-treated controls (Fig 6B-C). In the LI6601 model, treatment achieved 84.96% TGI together with significant survival benefit (Fig 6D-E). In the LI6306 model, 1E1-MMAE suppressed tumor growth by 53% and prolonged survival significantly compared with control animals (Fig 6F-G).

**Figure 6:**
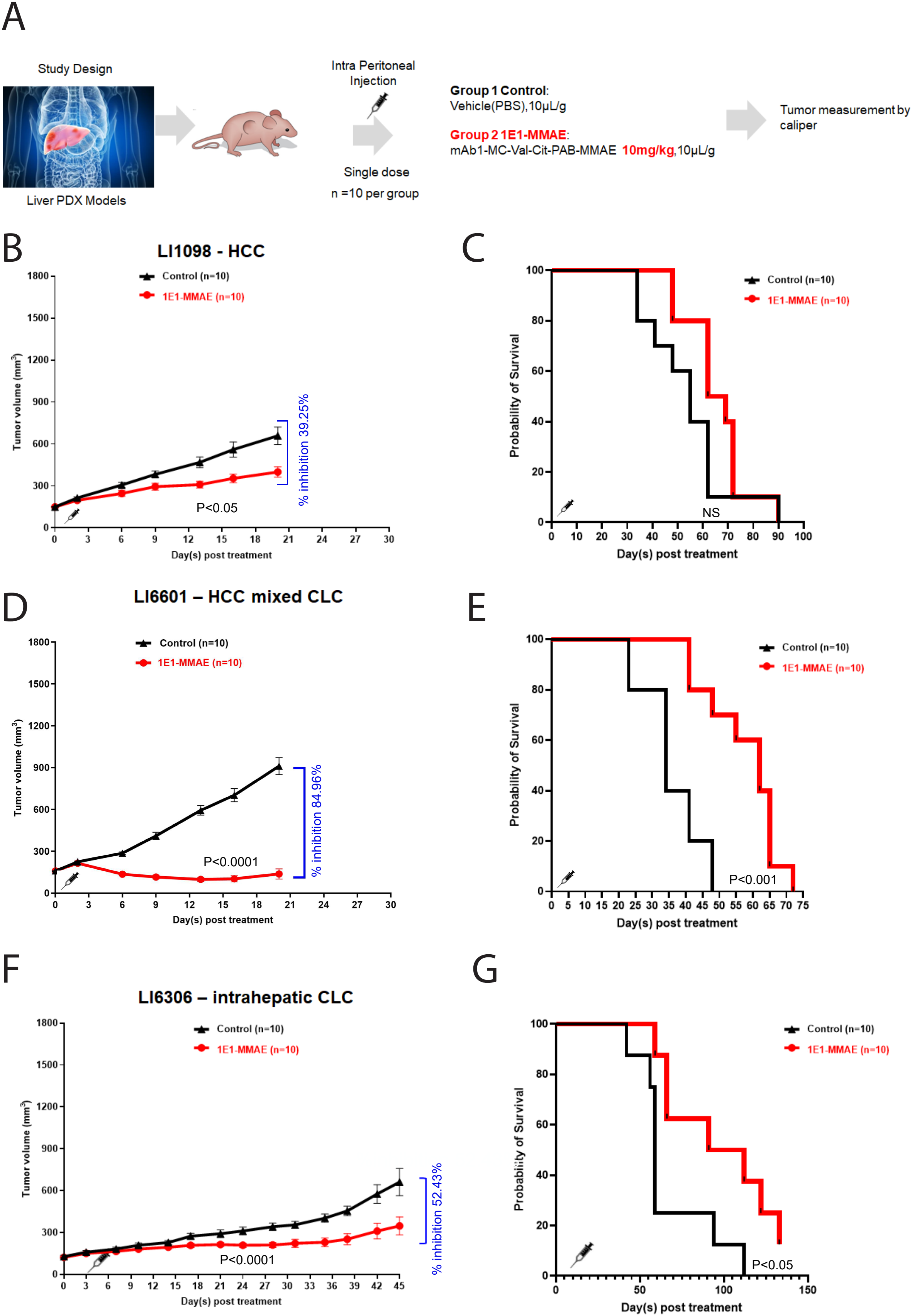
*In Vivo* efficacy of 1E1-MMAE in liver cancer patient-derived xenograft (PDX) models. **(A)** Schematic of the study design for *in vivo* evaluation of 1E1-MMAE in liver PDX models. Tumor volume in **(B)** and Survival analysis measurements in **(C)** of the LI1098 hepatocellular carcinoma (HCC) PDX model following 1E1-MMAE treatment. Tumor volume **(D)** and Survival analysis **(E)** in the LI6601 hepatocellular carcinoma (HCC) PDX model following 1E1-MMAE treatment. Tumor volume **(F)** and Survival analysis **(G)** in the LI6306 hepatocellular carcinoma (HCC) PDX model following 1E1-MMAE treatment. Tumor growth curves were analyzed by two-way ANOVA with multiple comparisons versus control. Survival was analyzed using the Kaplan–Meier method. Animals were euthanized when tumor volume reached 1,500 mm³ or when body weight loss exceeded 20%.

Collectively, these studies demonstrate consistent antitumor activity of 1E1-MMAE across diverse liver cancer PDX models. The observed efficacy supports the therapeutic potential of CNX-targeted ADCs.

## Discussion

In this study, we explore CNX as a target for therapeutic intervention against cancer. The project originates from the recent discovery that CNX is targeted to the cell surface after O-glycosylation and plays a critical role in ECM degradation (12). The genetic ablation of CNX in hepatocellular carcinoma (HCC) models induced a significant suppression of xenograft tumor growth. As CNX is dispensable for cell growth but essential for ECM degradation, the result is consistent with surface CNX playing a critical role in tumor establishment. Consistently, we observed and previously reported that CNX antibodies block tumor initiation (12). However, it remains possible that ER-localised CNX also plays a non-cell autonomous role in tumor growth.

Motivated by these observations, we generated human monoclonal antibodies targeting CNX and observed that most of them demonstrated inhibition of ECM degradation, albeit with variable efficacy. By contrast with other ER-resident proteins that have been targeted in cancer, such as GRP94, CNX has a transmembrane domain, suggesting the ability to be internalised after surface exposure (9). Consistently, CNX antibodies were efficiently incorporated by v-Src cells, which have elevated levels of GALA (26), whereas they did not in the same cells depleted of CNX and CRT. *In vivo*, fluorescent anti-calnexin antibodies accumulated in liver tumors in mice.

To identify tumors that harbor significant amounts of glycosylated Cnx, a proximity ligation assay was developed. Tn levels in a cell line measured by immunofluorescence or histochemistry scale proportionally to the degree of GALNTs activity in the ER (17). However, Tn levels in a variety of tissues and cell lines can be affected by the levels of expression of highly glycosylated proteins such as mucins. For instance, synovial fibroblasts can secrete an extracellular protein, hypothesised to be lubricin, that strongly binds to Tn-specific lectins like VVL and HPL (unpublished observation). The PLA assay allows a precise evaluation of Cnx glycosylation, integrating the expression levels of Cnx in the assay. Utilizing the PLA across a diverse cohort of cancer biopsies revealed the high prevalence of the Tn-modified glycoform of CNX (Tn-CNX) in HCC and cholangiocarcinomas.

Notably, Tn-CNX expression positively correlates with disease progression: markedly elevated in Grade 2, Grade 3, and metastatic HCC biopsies relative to hyperplastic, inflamed, and Grade 1 tissues. In contrast, Tn-CNX expression remains very low in healthy liver biopsies. Tn-CNX appears thus as a highly specific, cancer-associated glycoform. Using the PLA, a broad panel of cell line-derived (CDX) and patient-derived xenograft (PDX) liver models was stratified. We hypothesize that levels of Tn-CNX accurately predict surface CNX, based on previous results.

With a tool to identify promising models, we next tested the effects of targeting Cnx. While the naked CNX antibodies have shown activity *in vivo*, they did not lead to regression of large (>100 mm^3^) established tumors. Thus, we explored the targeting of CNX with ADC by conjugating a CNX antibody with the microtubule polymerisation inhibitor and anti-mitotic payload MMAE. This drug has been shown to have a large spectrum of activity against various tumors (27).

Cnx ADC demonstrated *in vivo* efficacy, potently suppressing tumor growth across multiple models characterized by elevated Tn-CNX expression, including the HuCCT-1 cholangiocarcinoma model, SNU-5 gastric carcinoma, and highly aggressive human HCC and cholangiocarcinoma PDX models (LI1098, LI6306, and LI6601). A single dose of anti-calnexin MMAE down to 5mg/kg is sufficient to provide durable suppression of tumor growth. The good correlation between Tn-CNX levels and CNX ADC efficacy in multiple liver cancer models suggests a strategy to stratify patients for precision targeting (28). Using a specific glycoform as a stratification strategy for ADC treatment has recently been demonstrated with the ADC DS-3939a directed against tumor-associated aberrantly glycosylated Muc1 (29). The use of a lectin based PLA approach demonstrated here would facilitate the detection of glycoforms with a relatively simple Immunohistochemistry protocol (30).

In summary, targeting surface Cnx with an ADC demonstrated marked anti-tumor activity on liver cancer models which expressed high levels of CNX-Tn and is a promising treatment option for patients with these difficult to treat cancer types.

## Material and Methods

### CRISPR/Cas9 Mediated Deletion of *CANX* in Huh 7 cell lines

Guide RNA (gRNA) targeting *CANX* ORF were designed using E-CRISP (e-crisp.org) and double stranded DNA oligos were annealed and ligated into pSpCas9(BB)-2A-GFP vector (pX458, Addgene 48138). 3ug of pX458-gRNA plasmid was transfected into 5×10^5^ Huh7 cells by using Lipofectamine® LTX (Invitrogen^TM^ LTX A12621). One day after transfection, GFP positive cells were FACS sorted and seeded onto 15cm dish for colony formation. Individual clone was picked 10-14 days after FACS sorting and expanded for genotyping. Genomic DNA (gDNA) was extracted from individual clone for genotyping using DNA digestion buffer (50 mM Tris-HCl pH8, 100 mM EDTA pH8, 100 mM NaCl, 1% SDS) supplemented with proteinase K (0.5 mg/ml) for overnight incubation at 55 °C with shaking. The next day, equal volume of isopropanol was added to precipitate gDNA at -20 °C for at least 30 minutes. After precipitation, the samples were spun at maximum speed at 4 °C for 30 minutes and supernatants were removed after that. The resulting gDNA pellets were then washed twice with 500 ul of 70% ethanol followed by centrifugation at maximum speed for 15 minutes to remove the ethanol wash. After two rounds of ethanol wash, the gDNA pellets were air dried and dissolved in TE buffer (pH8). Primer sequences for gRNA and genotyping PCR are listed in Table 1. To efficiently screen for colonies with potential gene knockout, fragment analysis with automated fluorescent capillary electrophoresis was performed to quantitate PCR products length. FAM-labelled forward primer was designed to amplify amplicons which contain the gRNA targeted region from individual clone. GeneMapper was then used to analyze amplicon size and sort for potential knockin or knockout clones. Genomic DNAs from individual colony were used as PCR template, amplified using HotStarTaq DNA Polymerase (Qiagen 203207). Once potential clones were identified, TOPO cloning (pCR2.1-TOPO vector, InvitrogenTM 450641) followed by Sanger sequencing were performed to validate knockout sequences.

**Table 1.**
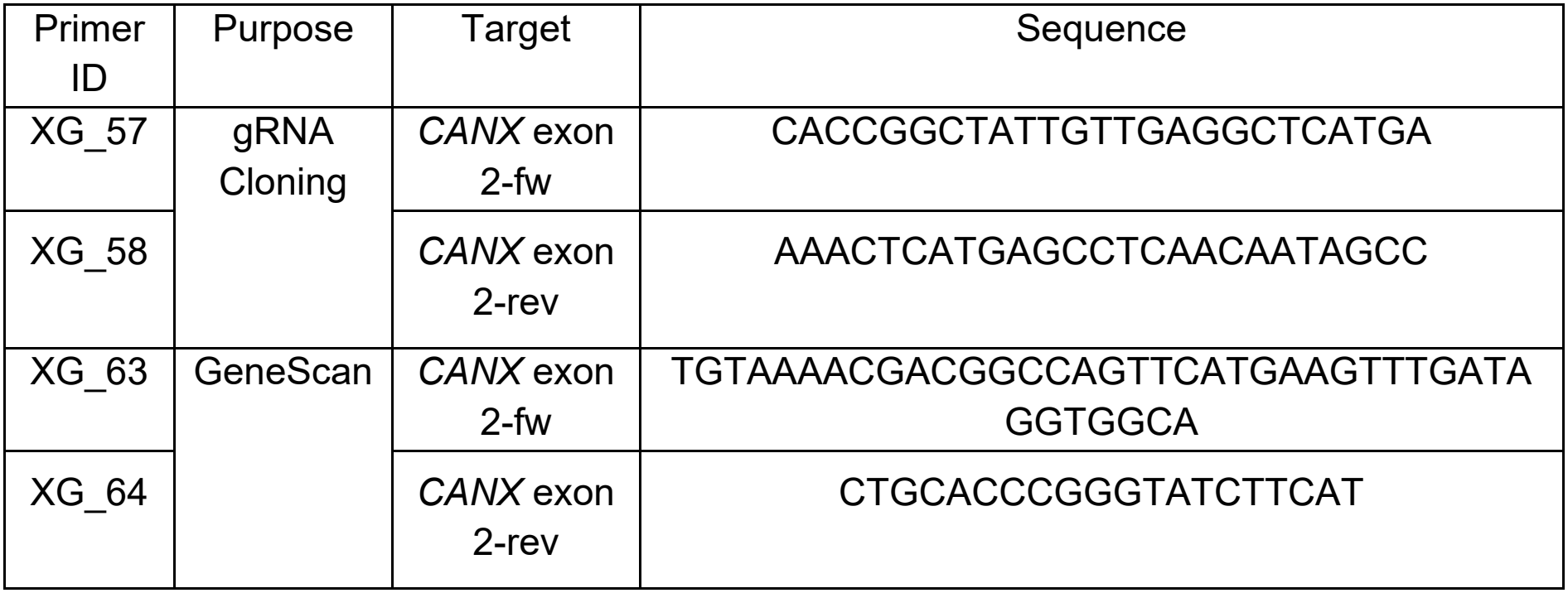
Primers used for cloning, Sanger sequencing and genotyping PCR.

### Antibody discovery from a phage display library

Anti-calnexin antibodies were identified from an in-house naive HX02 human Fab phage display library (Humanyx Pte Ltd) using an *in vitro* biopanning strategy. Recombinant human CNX fused to the Fc region of human IgG1 at the C-terminus (Sinobiological Cat. No. 13929-H02H) was biotinylated using the EZ-Link NHS-PEG4-Biotin labeling kit (Thermo Fisher Scientific, Cat. No. A39259). For both rounds of selection, the biotinylated CNX-hFc antigen was captured on M-280 streptavidin-coated magnetic beads (Life Technologies, Cat. No. 11205D). Two sequential rounds of biopanning were performed using decreasing concentrations of antigen. The concentration of biotinylated CNX-Fc was 100 nM during the first round and 10 nM during the second round. To reduce nonspecific enrichment of Fc-reactive clones to the Fc portion of the fusion protein, the phage were pre-absorbed with 2 μM human Fc prior to incubation with the CNX antigen. Following incubation with the antigen-coated beads, unbound phages were removed by repeated washing with PBS containing 0.1% Tween-20. The washing stringency was increased between the two selection rounds, with 8 washes performed in the first round and 15 washes in the second. Antigen-bound phages were eluted with 100 mM triethylamine to infect TG1 *Escherichia coli* cells (Lucigen, Cat. No. LGLC-60502-2) and rescued with M13KO7 helper phage (New England Biolabs, catalog no. N0315S). After completion of the second biopanning round, individual clones were isolated and Fab fragments were expressed in *E. coli* HB2151 cells (Stratagene). CNX-binding activity was evaluated by ELISA, and clones exhibiting specific binding were further characterized by DNA sequencing to identify unique antibody sequences.

### IgG production and purification

Selected Fab sequences were reformatted into full-length human IgG molecules by cloning into the pTT5 expression vector (National Research Council of Canada). Antibodies were transiently expressed in ExpiCHO-S cells using the ExpiCHO expression system (Thermo Fisher Scientific, Cat. Nos. A29129 and A29127). Heavy- and light-chain expression plasmids were co-transfected according to the manufacturer’s recommended procedure. At 8 days post-transfection, the cell cultures were harvested by centrifugation at 4,000 rpm for 10 min. The resulting supernatants were collected and passed through 0.22-μm filters to remove residual cells and cellular debris. Human IgG antibodies were purified from the filtered supernatants using Protein G agarose (Merck Millipore, Cat. No. 16-266) according to the manufacturer’s protocol. Following elution, the antibodies were dialyzed against 1× PBS at 4°C for 4–20 h, with three buffer exchanges. The purified antibodies were subsequently concentrated to approximately 1–2 mg/mL using 10-kDa molecular-weight-cutoff Vivaspin 20 centrifugal concentrators (Sartorius, Cat. No. VS2001) and stored for subsequent characterization.

### Affinity binding ELISA

The binding affinities of anti-calnexin (CNX) antibody clones were characterized by enzyme-linked immunosorbent assay (ELISA). Briefly, antibody clones were diluted to 10 nM in 50 mM carbonate buffer (pH 9.6) and coated onto ELISA plates by overnight incubation. Following coating, serial dilutions of recombinant human CNX(contains amino Acids 21-481) containing a C-terminal polyhistidine (His) tag (GenScript produced) were added to the antibody-coated wells and incubated to allow antigen–antibody binding. The wells were subsequently washed five times with phosphate-buffered saline containing 0.05% Tween-20 (PBST) to remove unbound antigen. Bound CNX-His was detected using an HRP-conjugated anti-His tag antibody (BioLegend, Cat. No. 652503) diluted 1:3,000.

### Binding affinity measurement by biolayer interferometry

The binding affinities of 15 antibody clones for recombinant calnexin (CNX) protein containing a C-terminal polyhistidine (His) tag (Sino Biological, Cat. No. 53126-M08H) were determined by biolayer interferometry (BLI) using an Octet RED96 system (Sartorius/ForteBio). Antibody clones were diluted to 1 μg/mL and captured onto Anti-Human IgG Fc Capture (AHC) sensors for 10 min. The sensors were subsequently immersed in kinetics buffer for 5 min to establish a stable baseline. Kinetics buffer consisted of phosphate-buffered saline (PBS) supplemented with 0.1% Tween-20 and 0.1% bovine serum albumin (BSA). Following baseline establishment, the antibody-loaded sensors were transferred into wells containing recombinant CNX-His at concentrations ranging from 200 nM to 0.39 nM in two-fold serial dilutions. Association was monitored for 6 min, followed by transfer of the sensors into kinetics buffer for 10 min to measure dissociation. All measurements were performed at 25°C. The resulting sensorgrams were analyzed using Octet System Data Acquisition Software version 9.0.0.4, and kinetic binding parameters were determined by fitting the data to a 1:1 Langmuir binding model.

### Antibody Conjugate Generation

1E1 human IgG1 for *in vivo* experiments was produced with contract research organisation partner Abzena and was >95% monomeric by analytical size exclusion chromatography. 1E1-MMAE ADC was produced with contract research organisation partner Abzena by conjugation of 1E1 with linker MC-Val-Cit-PAB-MMAE(maleimidocaproyl-valine-citrulline-p-aminobenzyloxycarbonyl-monomethyl auristatin E) and produced a drug antibody ratio of 3.8 by LC-MS which was 99% monomeric. Brentuximab vedotin was obtained from medchemexpress. 1E1-680 was generated with 1E1 IgG site directed conjugation at Fc site with glyclick kit(Genovis) in presence of AZDye 680 DBCO(Vector laboratories) and according to manufacturer’s recommendation for an incorporation of 2 labels per IgG.

### ECM degradation assay

Fluorescently labeled gelatin was prepared by conjugating gelatin (G1393, Sigma-Aldrich) to 5-carboxy-X-rhodamine succinimidyl ester (C-6125, Thermo Fisher Scientific). Sterile glass coverslips were coated with the rhodamine-conjugated gelatin for 20 minutes, followed by fixation in 0.5% (v/v) glutaraldehyde (15960, Electron Microscopy Sciences) for 40 minutes. Following extensive washing, the gelatin-coated coverslips were subsequently overlaid with 0.5 mg/mL type I rat tail collagen (354236, Corning), reconstituted in Dulbecco’s Phosphate-Buffered Saline (DPBS) supplemented with Ca²⁺ and Mg²⁺. Substrates were incubated at 37°C for 4 hours prior to cell seeding. Huh7 cells were seeded and incubated for 48 hours, after which they were fixed and stained with DAPI. Coverslips were then mounted onto glass slides. Matrix degradation was quantified by capturing 10–22 images per condition on a LSM800 confocal microscope (Zeiss) with a 40X oil objective across two independent biological replicates. Analysis was performed using ImageJ software, following previously established protocols (31). Briefly, fluorescent gelatin images were subjected to a uniform thresholding procedure across all conditions to determine the total area of degradation. The ImageJ cell counter plugin was utilized to quantify the total number of nuclei. Matrix degradation capacity was ultimately expressed as the total area of degraded gelatin normalized to the total cell count per field of view.

### Western blot and VVL-CoIP

HeLa cells (ATCC) were maintained in Dulbecco’s Modified Eagle Medium (DMEM) supplemented with 10% (v/v) fetal bovine serum (FBS). Reverse small interfering RNA (siRNA) transfections were performed utilizing a SMARTpool siRNA targeting either calnexin (CNX) or calreticulin (CRT) at a final concentration of 25 nM (Dharmacon/Revvity), as previously described (12). Huh7 cells harboring a stable inducible ER-G1 construct were seeded in 10 cm culture dishes in DMEM supplemented with 10% fetal calf serum (FCS). ER-G1 is composed of p33 ER Retention signal with human GALNT1(Q10472) inserted into inducible sleeping beauty transposon psBtet-GP and was cotransfected with SB100X transposase plasmid for stable Huh7 generation (32). Expression was induced by treating the cells with or without 1 μg/mL doxycycline for 24h. Following treatments, cells were harvested and lysed at 4 °C for 30 min in RIPA buffer (50 mM Tris, 200 mM NaCl, 0.5% NP-40) supplemented with cOmplete™ Protease Inhibitor Cocktail (Roche). Crude lysates were clarified by centrifugation at 13,000 × g for 10 min at 4 °C. The clarified lysates were then incubated overnight at 4 °C with agarose-bound Vicia villosa lectin (VVL) beads (Vector Laboratories). Post-incubation, the beads were washed three times with RIPA buffer. Precipitated proteins were eluted in 1× SDS sample buffer containing 5% β-mercaptoethanol and denatured by boiling at 95 °C for 5 min.

Protein samples were resolved by SDS-PAGE on 4–12% NuPAGE™ Bis-Tris gels (Invitrogen) at 180 V for 70 min. The resolved proteins were transferred onto nitrocellulose membranes utilizing the Trans-Blot Turbo Transfer System (Bio-Rad). Non-specific binding was blocked by incubating the membranes in 3% (w/v) bovine serum albumin (BSA) dissolved in TBST (50 mM Tris, 150 mM NaCl, 0.1% Tween-20) for 1 h at room temperature. Membranes were subsequently probed overnight at 4 °C with primary antibodies or biotinylated lectins in accordance with the manufacturers’ guidelines. Specifically, all the human isolated anti-CNX tested antibodies here were utilized at a concentration of 1 μg/mL in 3% BSA/TBST. Following three washes with TBST, the membranes were incubated for 1 h at room temperature with the appropriate horseradish peroxidase (HRP)-conjugated secondary antibodies or HRP-conjugated streptavidin. After three final TBST washes, immunoreactive bands were visualized via enhanced chemiluminescence (ECL) utilizing an Azure Western blot imaging system (Azure Biosystems).

### Internalisation assay

Previously characterized 3T3 v-Src and 3T3 v-Src CANX^-/-^ cells were maintained in Dulbecco’s Modified Eagle Medium (DMEM) supplemented with 10% (v/v) fetal bovine serum (FBS) (12). To achieve target knockdown, 3T3 v-Src CANX^-/^ cells were reverse-transfected with 25 nM CRT SMARTpool siRNA (Dharmacon/Revvity) for 72 hours prior to assay preparation. Cells were seeded at a density of 6,000 cells per well into fibronectin-coated 96-well plates, with all experimental conditions performed in triplicate. Following the transfection period, cells were incubated with 10 μg/mL of the indicated IgG antibodies for 4 hours at 37°C, then washed twice with PBS. Samples were fixed in 4% paraformaldehyde for 10 minutes at 37°C, permeabilized in PBS containing 0.2% Triton X-100 for 10 minutes, and blocked with 2% FBS in PBS for 1 hour. Cells were subsequently stained with an Alexa Fluor 647-conjugated secondary antibody and Hoechst nuclear dye (Molecular Probes) at manufacturer-recommended concentrations for 1 hour, followed by three terminal PBS washes. Image acquisition was performed using an Opera Phenix High-Content Screening System. Automated quantification was executed via the Spots module within Harmony software (Revvity). To generate the final metric, fluorescent spots smaller than 6 μm were enumerated and normalized to the total nuclei count per field. Metric data was then analyzed using GraphPad Prism (GraphPad Software) with a two way ANOVA test.

### Proximity Ligation assay

For Immunohistochemistry based approach, Formalin-fixed, paraffin-embedded (FFPE) tissue sections underwent standard deparaffinization and rehydration. Antigen retrieval was performed overnight at 60°C using Novocastra Epitope Retrieval Solution (pH 6.0, RE7113, Leica Biosystems). Sections were then washed twice for 5 minutes each with 0.1M phosphate buffer pH 7.4 (PBS). Tissues were permeabilized in PBS containing 0.2% Triton X-100 for 30 minutes, followed by a single wash in PBS. PLA was performed with NaveniFlex Tissue MR Atto647N kit (Navinci) according to manufacturer’s instruction with the following modifications: After permeabilization and to prevent non-specific binding, endogenous biotin and streptavidin were blocked by incubating samples with streptavidin blocking solution (Molecular Probes) for 30 min. Samples were rinsed twice for 5 min with PBS, followed by a 30-min incubation with biotin blocking solution (Molecular Probes). After an identical washing step with PBS, PLA blocking buffer (Navinci) was applied to the samples for 1 h. For primary antibody incubation, cells/slides were incubated overnight at 4°C in antibody diluent with biotinylated *Vicia Villosa* Lectin (VVL) (Vector Labs) at 2 μg/mL and rabbit anti-CNX antibody (ab22595, Abcam) at 1 μg/mL, which targets the C-terminal epitope of CNX. Negative Control rabbit antibody ab37415 was used to verify specificity of reaction. The next day, cells/slides were washed three times for 5 minutes with Tris-Buffered Saline with 0.05% Tween 20 (TBST). A secondary incubation was then performed at room temperature for 1 hour in Navinci antibody diluent, using a biotin mouse monoclonal antibody (Z021, ThermoFisher Scientific) at 1 μg/mL. Cells/Slides were washed three times 5 minutes with TBST. All subsequent steps with mouse Navenibody M2/Rabbit Navenibody R2, ligation, rolling circle amplification, hybridization and detection were then followed according to Navinci protocol recommendation. The NaveniFlex Tissue MR Atto647N reagents (Navinci) were used for detection, following the manufacturer’s recommended workflow. Cell sample used included Huh7 ER-G1 cells which were obtained from stable transfectant with SB100X transposase and sleeping beauty plasmid pSBTet-GP with human ER-GALNT1(ER-G1) insertion in tet-on inducible cloning site and induced with 1μg/ml doxycycline overnight (11,32). Tissue samples used included a mouse liver tumor section generated with ER-G1/NRasG12V/shp53 sleeping beauty plasmid with hydrodynamic tail vein injection from a previous study (19). Tissue microarray used were BC03118b (cholangio carcinoma/hepatocellular carcinoma focus) from TissueArray.com, LV8011(hepatocellular carcinoma grade progression) from US Biomax, Inc. (Rockville, MD), Cell Line Derived Xenograft (CDX) TMA-CP-MX-006, Liver PDX TMA-HP-LI-028 and TMA-HP-LI-052 from CrownBioscience.

Tissue slides were acquired using the Opera Phenix high-content screening confocal system with a 20× water immersion objective (NA 1.0) (Revvity). For cell-based imaging, acquisition was performed with a 63× water immersion objective. Fluorescence acquisition was carried out sequentially for Hoechst nuclear staining and PLA fluorescence signals in a single focal plane. For tissue segmentation, Harmony 4.7 was used (Revvity). Nuclei were identified using Method D, followed by the generation of a proximal extended cytoplasmic ring to derive PLA mean intensity per cell within the tissue section. Annotated field maps generated from image montages were used to identify and extract specific cell populations for each tissue core. Quantitative analysis was performed from a CSV generated file containing single-cell PLA intensity data associated with field number, which was processed using an R pipeline (available upon request). This pipeline was used to derive cell population for each core, corresponding to specific field locations. A fixed intensity threshold was defined for boundary of intensity for negative/weak, weak/medium, medium/high PLA intensity. The cell counts(N) of negative, low, medium, and high PLA-positive cells were then used to derive the H-score for each core according to the general formula.

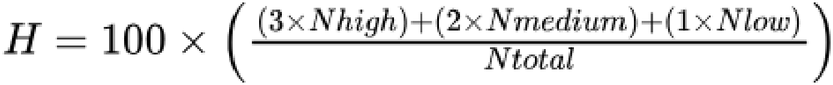

For cells: spots module detection in Harmony was used on an extended cytoplasmic ring to define a spot mask and calculate spots per cell. Analysis, graphs and statistical test were performed with R using ggplot2/dplyr package (33).

### Mouse protocol ethics

All animal experiments were conducted in accordance with the Institutional Animal Care and Use Committee (IACUC) guidelines of the Biological Resource Centre, Biomedical Sciences Institute, A*STAR (Singapore), and complied with all relevant ethical regulations for animal research. The study was approved under IACUC protocol 251909. All ADC mouse studies were performed by Crownbiosciences.

### Cytotoxic assay

SNU-5 cells of passage 5-10 were cultured in IMDM (Iscove’s Modified Dulbecco’s Medium) supplemented with 20% FBS. HuCCT-1(JCRB cell bank) of passage 5-10 were cultured in RPMI 1640 medium containing 10% FBS. HuCCT-1 were seeded at 2000cells/well, SNU-5 at 8000 cells/well at 40μl/well in 384 well plate. SNU-5 were seeded with initial presence of DRAQ7 3μM live/dead dye (Biolegend). After 4 hours of initial incubation, 10μl ADC prepared at 5X concentration was then added on the side wall of the well to ensure minimal disturbance to cell position. Plate was acquired with an Incucyte SX5 (Sartorius) system. For HuCCT-1 basic, phase contrast was captured with a 20X objective. A confluence cell mask was established with basic analysis module (Sartorius) after 96H incubation. For SNU-5 signal at day 5 was recorded for phase contrast and NIR channel with 20X objective. Non-adherent cell by cell module (Sartorius) was then used to establish (DRAQ7) NIR average signal per cell. Advanced classification module (Sartorius) was used to delineate DRAQ7+/DRAQ7- cells and %DRAQ7 positive cells. %DRAQ7 positive cells metric was used for SNU-5 cells. Confluence area mask metric was used for HuCCT-1. 4 parameters logistic curve fit with Graphpad prism was then performed with these normalized metrics. Experiment was performed with triplicate well for each concentration tested.

### Cell line-derived xenograft (CDX) models

Cell line-derived xenograft (CDX) tumors were established by subcutaneous injection of tumor cells into the flank of 6–8-week-old immunodeficient mice. Tumor cells were prepared under sterile conditions and resuspended in phosphate-buffered saline (PBS) mixed 1:1 (v/v) with Matrigel (Corning) immediately before implantation. A maximum injection volume of 150 μL was administered using sterile, single-use 30-gauge needles. HepG2 cells (5 × 10^6^ cells) were implanted into male NSG mice, HuCCT-1 cells (5 × 10^6^ cells) into female NOD/SCID mice, and SNU-5 cells (1 × 10^7^ cells) into female SB17/SCID mice. Prior to inoculation, mice were anesthetized with isoflurane (1–5%) to minimize discomfort. The injection site on either flank was shaved and disinfected with 70% ethanol before cell implantation. Animals were monitored regularly for tumor growth and general health. Humane endpoints included tumors exceeding the protocol-approved maximum diameter (1.0–1.5 cm), tumor ulceration, necrosis, or infection, and body weight loss exceeding 10% within 24 hours or 20% within 48 hours, at which point animals were humanely euthanized. The HepG2 xenograft studies were performed at the Biological Resource Centre, Biomedical Sciences Institute, A*STAR (Singapore), whereas the HuCCT-1 and SNU-5 xenograft studies were conducted at Crown Bioscience (China).

### Patient-derived xenograft (PDX) models

PDX *in vitro* and *in vivo* studies were conducted at Crown Bioscience (China). Cryopreserved tumor fragments from established PDX models (LI1098, LI6601, and LI6306) were expanded in donor mice, harvested, and subsequently implanted into recipient mice. Each mouse was inoculated subcutaneously in the right upper flank with a tumor fragment measuring approximately 2–3 mm in diameter. The LI1098 model was established in 6–8-week-old BALB/c nude mice, whereas the LI6306 and LI6601 models were established in 6–8-week-old NOD/SCID mice. Prior to implantation, mice were anesthetized with isoflurane (1–5%) to minimize discomfort. The implantation site was shaved and disinfected with 70% ethanol before tumor implantation. Animals were monitored regularly for tumor growth, body weight, and overall health. Humane endpoints included tumors exceeding the protocol-approved maximum diameter of 1.5 cm, tumor ulceration, necrosis, or infection, and body weight loss exceeding 10% within 24 hours or 20% within 48 hours. Animals meeting any humane endpoint criteria were euthanized in accordance with the approved animal protocol.

### *In vivo* fluorescence imaging

Mice bearing HepG2-Luc cell-derived xenograft tumors (∼500 mm³; approximately 1 cm in diameter) were used for in vivo fluorescence imaging. The anti-CNX antibody (1E1) was conjugated to Alexa Fluor® 680 (1E1-680) as previously described and diluted in sterile phosphate-buffered saline (PBS) to a final concentration of 2.7 μg/μL. An anti human control IgG conjugated to Alexa Fluor® 647 (IgG-647; Cat. No. A21445, Invitrogen) with a degree of labelling of 3-6 was used as the isotype control. Before imaging, the skin surrounding the tumor was shaved using electric clippers followed by depilatory cream to minimize background fluorescence. Mice received a single intravenous tail-vein injection of either 200 μg (≈ 8 mg/kg for a 25 g mouse) of 1E1-680 or of control IgG-647 in a total volume of 100 μL PBS.

Fluorescence imaging was performed using an IVIS Spectrum In Vivo Imaging System (PerkinElmer). Mice were anesthetized with isoflurane before image acquisition. Images were acquired using identical imaging parameters (excitation 675 nm, emission 720 nm, fluorescence mode, low illumination, binning factor 8, f/8 aperture, and 2-second exposure time). Following the final imaging time point, mice were euthanized, and major organs were harvested and placed in chilled PBS for ex vivo fluorescence imaging. Ex vivo images were acquired using identical instrument settings except with excitation at 605 nm, emission at 700 nm, and a 1-second exposure time. Fluorescence intensity was quantified as radiant efficiency within manually defined regions of interest (ROIs) using Living Image software.

### Antibodies treatment

To evaluate the therapeutic efficacy of targeting the GALA pathway, mice bearing established tumors were treated with CNX-ADC, including 1E1-MMAE and 1E1-DXD. All ADCs were generated by Abzena. The HuCCT-1, SNU-5, and PDX efficacy studies were conducted by Crown Bioscience (China). The treatment regimen for each tumor model is described in the corresponding figure legends.

Mice were randomized into treatment groups when the mean tumor volume reached approximately 100–200 mm³ using the matched distribution method implemented in StudyDirector™ software (version 3.1.399.19). The day of randomization was designated as Day 0, and treatment was initiated on the same day. Animals received intraperitoneal (i.p.) injections of ADCs or phosphate-buffered saline (PBS) as the vehicle control according to the study design.

Animals were monitored daily for general health, clinical signs, and treatment-related toxicity. Body weight and tumor dimensions were measured twice weekly following randomization. Tumor volume was calculated using the formula V = (L × W²)/2, where *L* is the longest tumor diameter and *W* is the diameter perpendicular to *L*. Tumor and body weight measurements were recorded using StudyDirector™ software. Tumor measurements were performed by investigators blinded to treatment allocation.

Animals were euthanized upon reaching predefined humane endpoints, including tumor volume exceeding 1,500 mm³, body weight loss greater than 20% relative to the Day 0 body weight, tumor ulceration or necrosis, or other signs of severe distress, in accordance with the approved IACUC protocol. Tumor growth, survival, and body weight data were analyzed using GraphPad Prism (GraphPad Software).

### Cell viability assessment of PDX tumor cells

The antitumor activity of 1E1-MMAE was evaluated using freshly isolated tumor cells from four PDX models in a three-dimensional (3D) methylcellulose clonogenic assay performed by Crown Bioscience (China).

PDX tumors maintained at the Crown Bioscience HuPrime animal facility were harvested when they reached the appropriate size. Tumors were mechanically minced and enzymatically dissociated using collagenase or a Tumor Dissociation Kit (Miltenyi Biotec) to generate single-cell suspensions. Following filtration through a 70-μm cell strainer, cells were washed with phosphate-buffered saline (PBS), and red blood cells were removed using ACK lysis buffer when required. Cells were resuspended in the appropriate culture medium and mixed with methylcellulose to achieve a final methylcellulose concentration of 0.65% and a final cell density of 2.2 × 10^5^ cells/mL.

Aliquots (90 μL) of the cell suspension were seeded into 96-well plates in triplicate and incubated overnight at 37°C in a humidified atmosphere containing 5% CO₂. On the following day (Day 0), baseline cell viability (T₀) was determined using the CellTiter-Glo® Luminescent Cell Viability Assay (Promega) according to the manufacturer’s instructions. 1E1-MMAE was subsequently added at the indicated concentrations in a final assay volume of 100 μL per well.

After 5 days of treatment, cell viability was quantified using the CellTiter-Glo® assay. Luminescence was measured using either an EnVision Multilabel Plate Reader (PerkinElmer) or a Spark multimode microplate reader (Tecan). Cell viability was normalized to vehicle-treated controls, and dose–response curves and IC₅₀ values were generated using GraphPad Prism.

## Acknowledgement

This work was supported by A*STAR Gap Grant I25D1AG001/124DAAG046. The author(s) used artificial intelligence tools to assist with production of illustration of figure 2A, checking grammar and improving clarity of language in this manuscript. Tools were not used to generate original research content, data, or conclusions. The author(s) reviewed and edited all output and take full responsibility for the content of this publication. The authors gratefully acknowledge Kristina Rutkute for her valuable support in project coordination throughout the course of this work.

## Author Contribution

**X. Le Guezennec:** Conceptualization, data curation, formal analysis, investigation, methodology, project administration, validation, visualisation, writing-original draft. **AT. Nguyen:** Conceptualization, data curation, formal analysis, investigation, methodology, project administration, validation, visualisation, writing-original draft. **J. Chia:** Conceptualization, data curation, formal analysis, investigation, methodology, project administration, validation, visualisation, writing-original draft. **HM. Loh:** Data curation, formal analysis, investigation, methodology, validation, visualisation. **KM. Tham:** Data curation, formal analysis, investigation, project administration, validation, visualisation. **EZX. Ngoh:** Data curation, formal analysis, investigation, methodology, project administration, validation, visualisation, writing-original draft. **GP Heathers** Conceptualization, project administration, resources, supervision, funding acquisition. **CI. Wang** Conceptualization, formal analysis, investigation, methodology, project administration, resources, supervision, funding acquisition. **F. Bard** Conceptualization, formal analysis, investigation, methodology, project administration, resources, supervision, funding acquisition, writing-original draft.

## Conflict of Interest

There is potential Competing Interest. X.L.G., A.T.N, J.C, G.P H, CI. W and F.B. have active participation with Albatroz therapeutics Pte Ltd. Multiple patent Applications in which authors X.L.G., A.T.N, J.C, K.M.T, E.Z.X.N., CI.W and F.B have been filed in relation to the work presented in this study: USA 18/992129, 63/697004, 63/614286. The other authors declare no competing interests.

