## Supplemental Figure for "Conditional surface exposition of Calnexin enables Antibody-Drug Conjugate Targeting in Liver Tumors"

**Supplementary Figure 1: Additional information on isolation of Human CNX antibodies who inhibit ECM degradation. (A)** Overview of detection strategy for monoclonal Fab phage ELISA: a biotinylated human CNX antigen is coated to well surface to which human Fab antibody with affinity for CNX will be bound. An anti-human Fab coupled Horse radish peroxidase antibody is used for detection of bound Fab antibody signal **(B)** ELISA Raw data for 5x96 well test of Fab clones in supernatant soluble expression from CNX bound enriched Fab antibody pool against biotinylated human CNX antigen coated to well surface. **(C)** Overview of representative images for ECM degradation assay test of figure 2A with representative fluorescence images of gelatin and nuclei from selected antibody test in Huh7 cells. Controls include either untreated cells or treated cells with control hIgG, commercial anti-CNX ab22595, and a previously described anti-CNX scFv (5,6). Scale bar = 20 µm.

**Supplementary Figure 2 : *In vivo* fluorescence imaging of Alexa Fluor 680–conjugated 1E1 (anti-CNX antibody) in tumor-bearing mice. (A)** Representative *in vivo* (whole-body) and ex vivo (dissected organs) fluorescence imaging of 1E1–680 or control human IgG1–647 at 1 day post tail-vein injection. Imaging was performed using consistent acquisition settings. **(B)** Quantification of fluorescence signals in tumors and major organs, presented as average radiant efficiency. Each data point represents an individual region of interest (ROI).

**Supplementary Figure 3. *In situ* proximity ligation assay profiling of CNX-Tn across progressive hepatocellular carcinoma grades. (A)** Representative image of the CNX Tn PLA of human tissue microarray Biomax LV8011: clinical hepatic biopsies cores represent normal architecture (N), chronic inflammation (I), hyperplasia (Hp), histological differentiation grades 1–3 (G1–G3), and metastatic secondary lesions (M). Scale bar = 2 mm **(B)** Microarray core quantification of digital CNX Tn PLA H-scores across each distinct histological type as defined in A: Statistical significance compared to the normal (N) cohort was assessed using a Student's t-test (* $P < 0.05$, *** $P < 0.001$). **(C)** Quantitative stratification demonstrating the percentage proportion of tissue cores within each core grade group exhibiting low, intermediate, or high-tier PLA H-scores.

**Supplementary Figure 4: Dose-Response Analysis of 1E1-MMAE in HUCCT-1 Cholangiocarcinoma. (A)** Schematic of the experimental design for *in vivo* evaluation of dose-dependent therapeutic efficacy of 1E1–MMAE in the HuCCT-1 CDX model. Tumor-bearing mice were administered 1E1–MMAE at escalating doses (1, 2.5, 5, 7.5, and 10 mg/kg) either single or double injection according to the study design. **(B)** Tumor growth curves ($mm^3$) and tumor-to-control (% T/C) analyses of antitumor activity of 1E1–MMAE in the HuCCT-1 model. **(C)** Comparison of single and double dosing regimens at 5, 7.5, and 10 mg/kg). Tumor volumes are presented as mean ± SEM of n=5.

**Supplementary Figure 5: Selection of liver PDX models based on PLA assay and 3D cell viability following 1E1-MMAE treatment. (A)** PLA analysis of presence of Tn O-glycosylated CNX in liver PDX tumor microarrays. Bar charts present PLA H-Score for each PDX model. Representative PLA staining and nuclei stain are shown negative PLA control (healthy liver) and PLA positive control (ER-G1/shp53/NRas-G12V tumor) and for four PDX tumors: LI6675, hepatocellular carcinoma (HCC) with extensive necrosis, grade II–III, with adjacent nodular cirrhosis (G2S3); LI1098, HCC of the right lobe, grade II, with adjacent hepatic tissue (G1S1); LI6306: Hepatocellular Carcinoma (HCC) / Intrahepatic cholangiocarcinoma , moderately differentiated; LI6601, cholangiocarcinoma, grade II–III, with adjacent hepatic tissue (G1S3) carcinoma, moderately differentiated. **(B)** 3D cell viability assay outcome of four liver PDX models following treatment with 1E1-MMAE across a concentration range of 0–133nM. PDX-derived cells were cultured in a 3D methylcellulose clonogenic assay and treated for 5 days at 37 °C with 5% $CO2$. Cell viability was measured using the CellTiter-Glo (CTG) assay. Dose-response curves and IC50 values(dashed line) were calculated using GraphPad Prism.

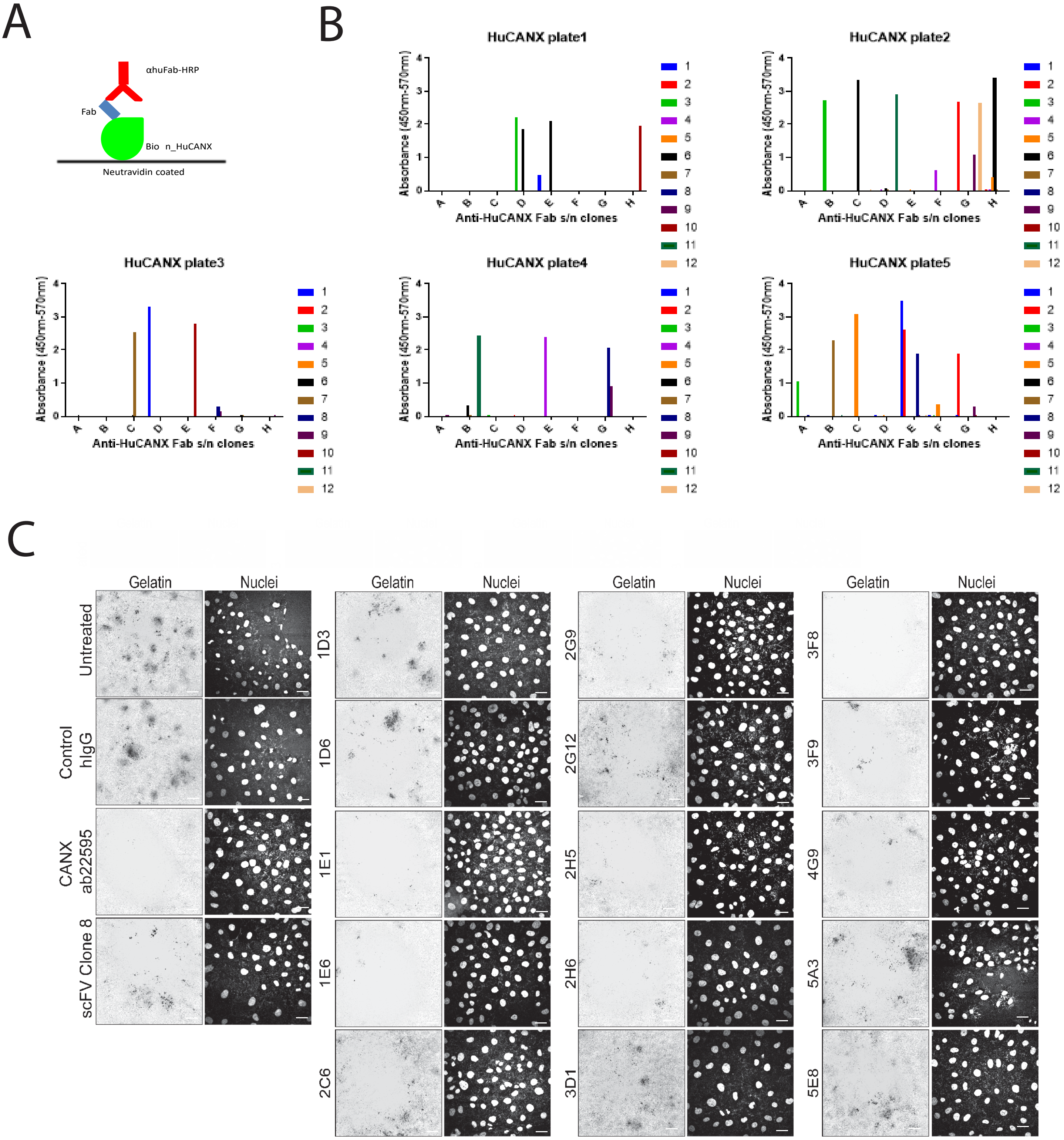

A
αhuFab-HRP
Fab
Bio n_HuCANX
Neutravidin coated
B
HuCANX plate1
Absorbance (450nm-570nm)
0 1 2 3 4
A B C D E F G H
Anti-HuCANX Fab s/n clones
1 2 3 4 5 6 7 8 9 10 11 12
HuCANX plate2
Absorbance (450nm-570nm)
0 1 2 3 4
A B C D E F G H
Anti-HuCANX Fab s/n clones
1 2 3 4 5 6 7 8 9 10 11 12
HuCANX plate3
Absorbance (450nm-570nm)
0 1 2 3 4
A B C D E F G H
Anti-HuCANX Fab s/n clones
1 2 3 4 5 6 7 8 9 10 11 12
HuCANX plate4
Absorbance (450nm-570nm)
0 1 2 3 4
A B C D E F G H
Anti-HuCANX Fab s/n clones
1 2 3 4 5 6 7 8 9 10 11 12
HuCANX plate5
Absorbance (450nm-570nm)
0 1 2 3 4
A B C D E F G H
Anti-HuCANX Fab s/n clones
1 2 3 4 5 6 7 8 9 10 11 12
C
Gelatin Nuclei
Untreated
Control hIgG
CANX ab22595
scFV Clone 8
Gelatin Nuclei
1D3
1D6
1E1
1E6
2C6
Gelatin Nuclei
2G9
2G12
2H5
2H6
3D1
Gelatin Nuclei
3F8
3F9
4G9
5A3
5E8


**Sup Figure 1**

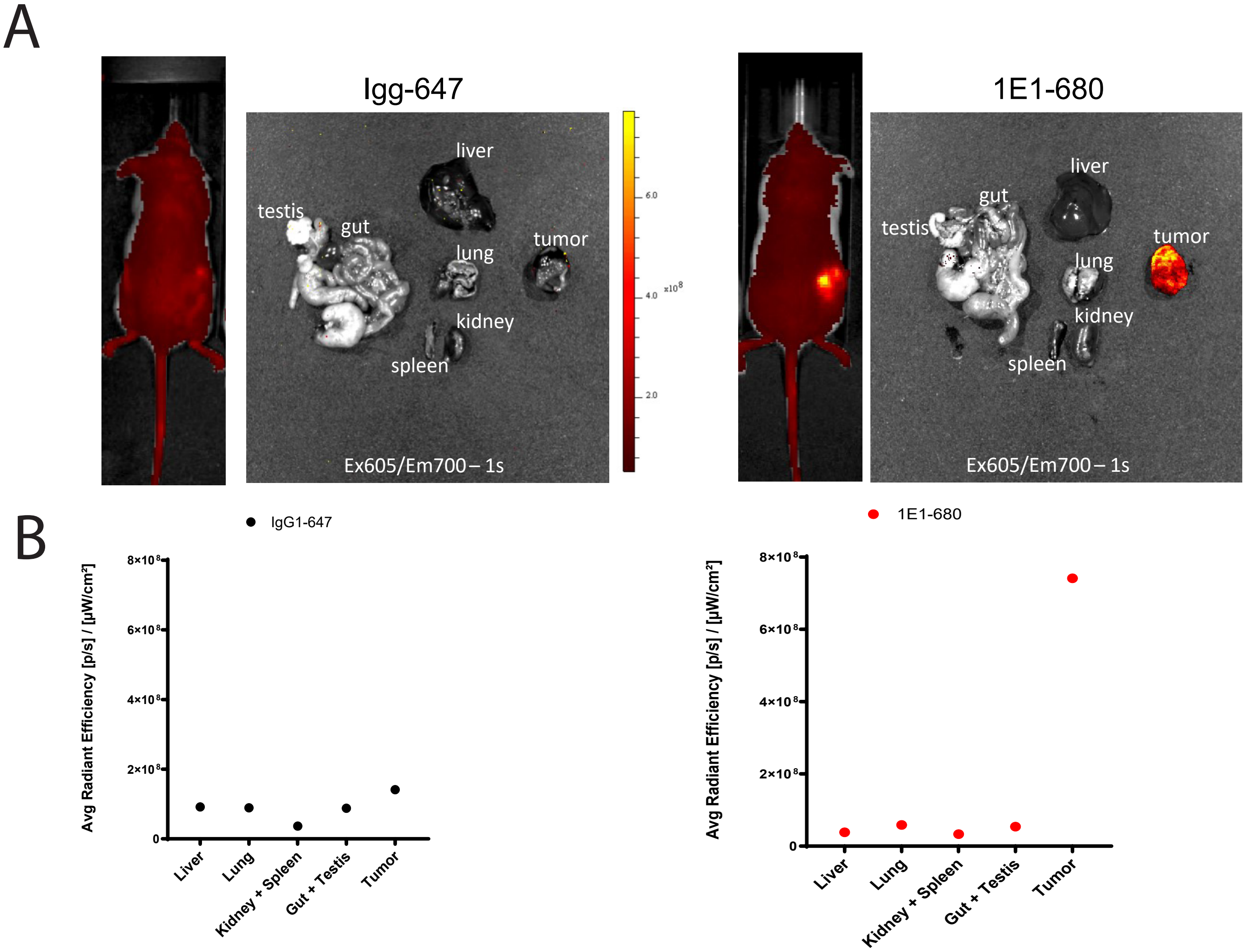

A
Igg-647
testis
gut
liver
lung
tumor
kidney
spleen
Ex605/Em700 – 1s
6.0
4.0
2.0
x10⁸
1E1-680
testis
gut
liver
lung
tumor
kidney
spleen
Ex605/Em700 – 1s
B
IgG1-647
Avg Radiant Efficiency [p/s] / [µW/cm²]
$8×10^8$
$6×10^8$
$4×10^8$
$2×10^8$
0
Liver
Lung
Kidney + Spleen
Gut + Testis
Tumor
1E1-680
Avg Radiant Efficiency [p/s] / [µW/cm²]
$8×10^8$
$6×10^8$
$4×10^8$
$2×10^8$
0
Liver
Lung
Kidney + Spleen
Gut + Testis
Tumor


Sup Figure 2

**A**

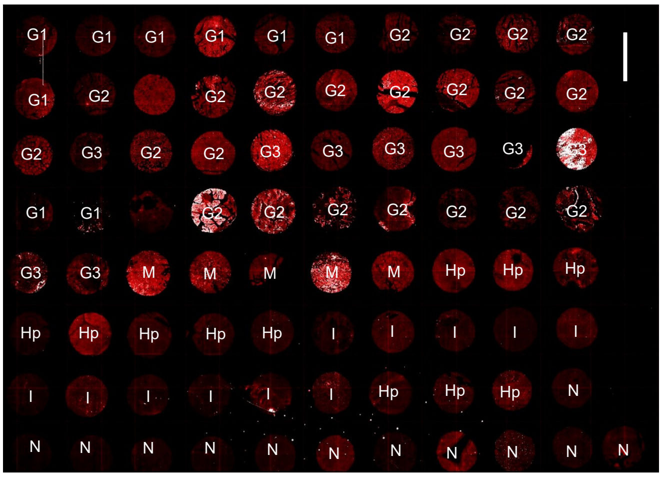


**B**

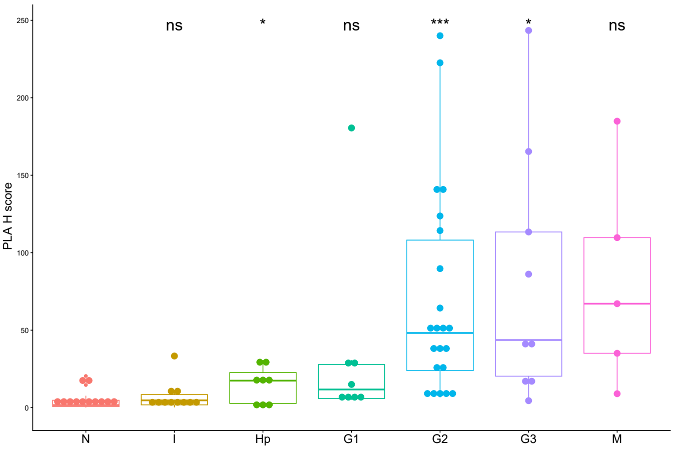


**C**

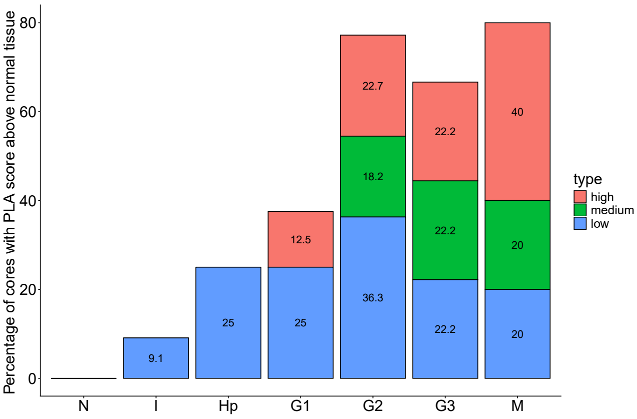


Sup Figure 3

# A

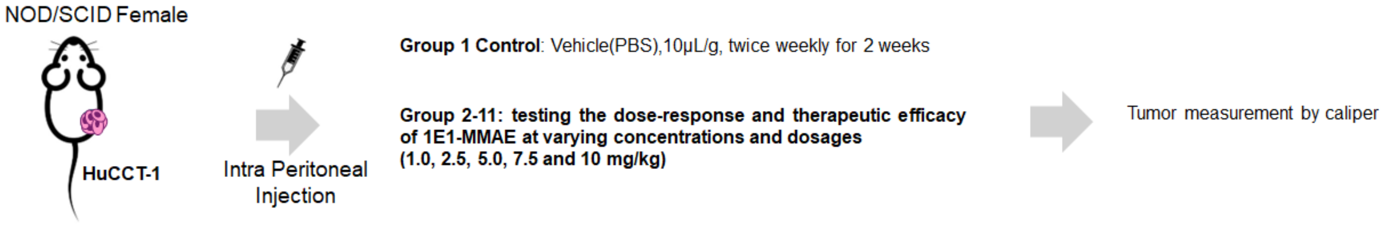


# B

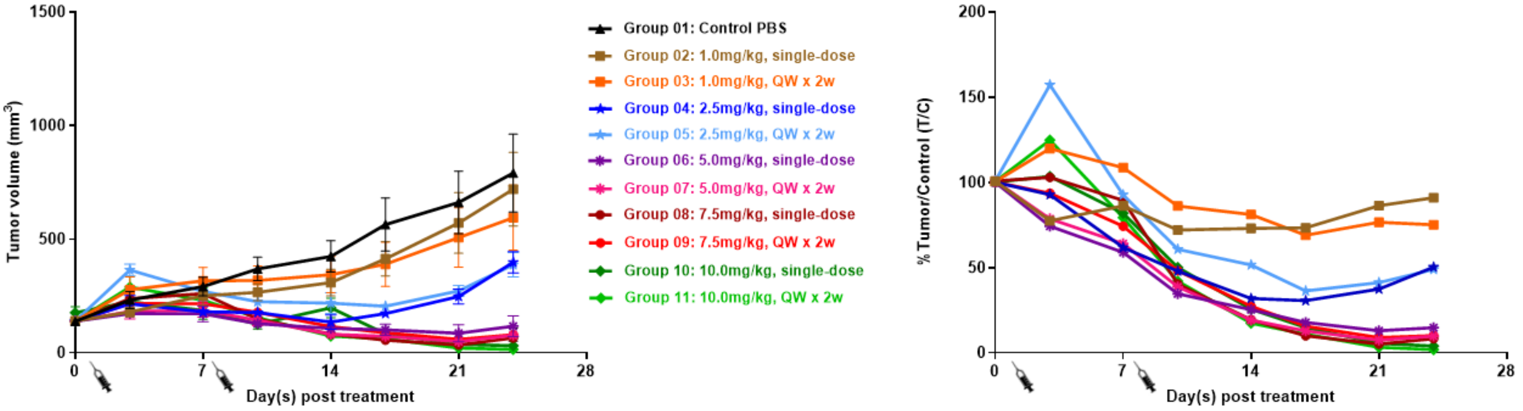


# C

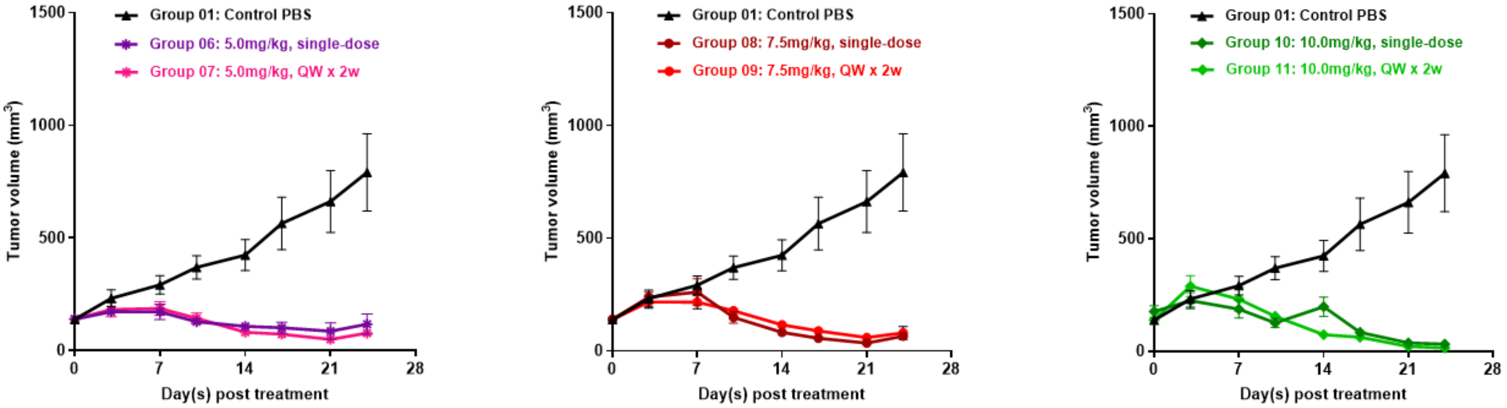


Sup Figure 4

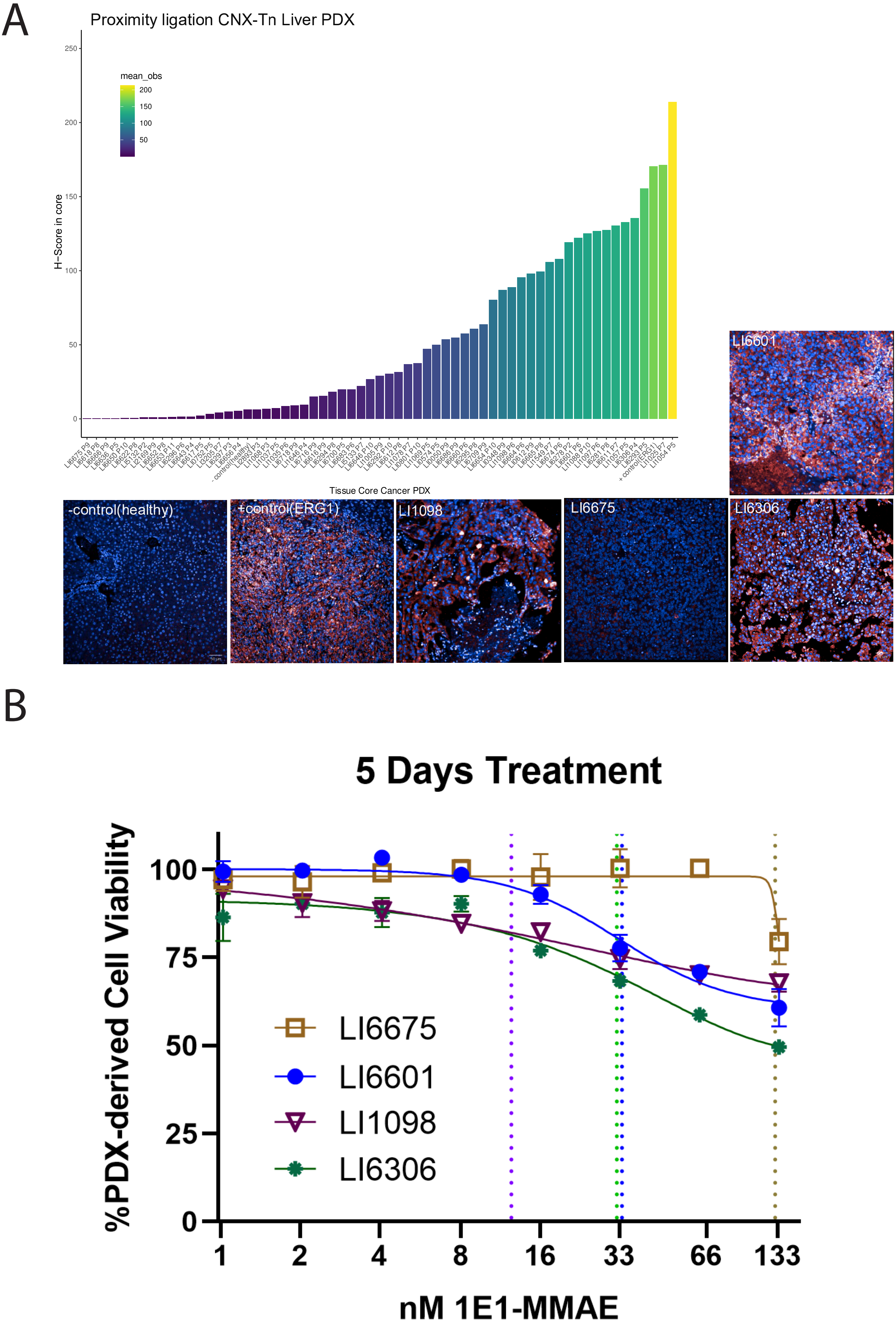

A
Proximity ligation CNX-Tn Liver PDX
H−Score in core
250
200
150
100
50
0
mean_obs
200
150
100
50
LI6675 P9
LI6618 P8
LI6666 P9
LI6636 _P5
LI6650 P10
LI6622 P8
LI5132 P2
LI2169 P9
LI6652 P8
LI6653 P11
LI6296 P6
LI6643 P4
LI6617 P5
LI0752 P5
LI3205 P7
LI6297 P3
LI6656 P4
- control(healthy)
LI2893 P3
LI1068 P3
LI1037 P5
LI1035 P6
LI6718 P9
LI1646 P4
LI6716 P9
LI6616 P9
LI6294 P8
LI6700 P5
LI6683 P6
LI5133 P7
LI6646 P10
LI1005 P9
LI6292 P10
LI6612 P8
LI1078 P7
LI0801 P10
LI1069 P5
LI0574 P5
LI0050 P9
LI6686 P9
LI6660 P6
LI6295 P8
LI6709 P9
LI6654 P10
LI0348 P9
LI1098 P6
LI6664 P6
LI0612 P9
LI6665 P8
LI1549 P7
LI6674 P6
LI6278 P2
LI6601 P6
LI1088 P10
LI1097 P6
LI6281 P8
LI6611 P7
LI1057 P5
LI6306 P4
LI6293 P5
+ control(ERG1)
LI1025 P7
LI1054 P5
Tissue Core Cancer PDX
LI6601
-control(healthy)
50 µm
+control(ERG1)
LI1098
LI6675
LI6306
B
5 Days Treatment
%PDX-derived Cell Viability
100
75
50
25
0
LI6675
LI6601
LI1098
LI6306
1
2
4
8
16
33
66
133
nM 1E1-MMAE


Sup Figure 5
